# Wide-scale genetic structure, diversity, and connectivity of Asian black bears (*Ursus thibetanus*) across the range of the Japanese subspecies

**DOI:** 10.64898/2026.12.05.766387

**Authors:** Ririko Koido, Naoki Ohnishi, Yoshiaki Tsuda

## Abstract

Wildlife species are integral to forest ecosystems, and characterizing their range-wide genetic variation is essential for preserving the evolutionary potential of both species and ecosystems. Here, we evaluated the population genetic structure and regional genetic status of the Japanese subspecies of the Asian black bear (*Ursus thibetanus japonicus*) across its distribution. We analyzed 16 nuclear microsatellite loci from 1,857 individuals and mitochondrial DNA (mtDNA) control region sequences from 1,052 individuals. The mtDNA analyses identified 63 haplotypes that formed three major lineages: eastern, western, and southern. Nuclear STRUCTURE analysis revealed 16 biologically meaningful genetic clusters. The main genetic gap occurred across the Japanese Alps, along the Itoigawa–Shizuoka tectonic line in central Honshu, as observed in other organisms, including oak species. Local genetic clusters and estimated effective migration surfaces identified reduced connectivity across several major basins and urbanized landscapes, suggesting that non-forest habitats restrict gene flow. Comparisons of spatial genetic structure across markers and sexes supported female philopatry and male-biased dispersal. Genetic diversity and effective population size (*N*_e_) varied markedly among regions, with relatively high values in central Honshu and low values in several northern and western peripheral populations. Some populations with low diversity nevertheless contributed positively to between-population allelic diversity, highlighting their conservation significance. Together, these findings suggest that historical processes, landscape heterogeneity, and sex-biased dispersal have jointly shaped genetic variation in Japanese black bears, providing a genetic basis for evaluating regional conservation status and refining management units.

## Introduction

Population genetic structure reveals important insights into the evolutionary and demographic processes shaping biodiversity and informing conservation and management (Avise, 2000; Tammeleht et al., 2010; Frankham et al., 2017). In species with continuous distributions, genetic structure is expected to vary along continuum from gradual genetic differentiation with geographic distance due to limited dispersal (isolation by distance) to discrete population subdivisions associated with physical or ecological barriers to gene flow (Geffen et al., 2004; Musiani et al., 2007; Pilot et al., 2012; Reding et al., 2012; Latch et al., 2014). In highly mobile species, extensive gene flow can obscure genetic subdivision, making it difficult to disentangle the effects of geographic distance and barriers (Waples and Gaggiotti, 2006; Latch et al., 2014). Historical events, such as glacial–interglacial cycles and crustal deformation, can leave lasting genetic signatures that persist despite ongoing gene flow (Avise, 2000; Lessa et al., 2003; Rueness et al., 2003; Tsuda and Ide, 2005; Weckworth et al., 2012). The extent to which these historical signatures persist depends on the magnitude of gene flow among and within populations, and may vary across genetic markers with different modes of inheritance (Excoffier et al., 2009; Tsuda et al., 2017). Contemporary landscape and ecological heterogeneity—including topography, climatic conditions, vegetation, and resource availability—can also regulate dispersal and gene flow, promoting population differentiation (Geffen et al., 2004; Tsuda et al., 2010; Mager et al., 2014). Thus, population structure reflects the combined influence of historical, ecological, and behavioral processes operating across multiple spatial and temporal scales (Foll and Gaggiotti, 2006). Genetic data provide a robust framework for reconstructing demographic history, evaluating contemporary connectivity, and identifying local populations of evolutionary and conservation significance.

The Asian black bear (Moon bear: *Ursus thibetanus*), which inhabits a broad range of forest ecosystems from Iran to Japan (Servheen, 1990), provides a useful system for investigating the historical and contemporary processes shaping population genetic structure across spatial scales. At the eastern edge of this range, the Japanese subspecies (*U. t. japonicus*, hereafter, Japanese black bear) has long been isolated from continental populations and persisted through repeated Quaternary climatic oscillations that altered cool-temperate forest distributions (Tsukada, 1985; Hayashi et al., 2017). Indeed, beech (*Fagus crenata*) and deciduous oaks, particularly *Quercus crispula* and *Q. serrata*, are important components of these forests, which provide critical habitats and food resources for Japanese black bears. Therefore, historical shifts in their distribution may have influenced the demographic history and connectivity of bear populations. Similar demographic responses to Quaternary environmental change have been documented in forest trees and associated organisms (Tsuda et al., 2015, 2017), suggesting that the genetic structure of Japanese black bears may retain signatures of historical forest ecosystem dynamics.

Previous mitochondrial DNA analyses of Japanese black bears have identified three major phylogeographic lineages corresponding to the eastern, western, and southern regions of the archipelago, suggesting an ancient divergence dating back 100–500 ka (Ohnishi et al., 2009; Wu et al., 2015). More recent nuclear genomic studies have further clarified the evolutionary history and broad-scale population structure of Japanese black bears. Whole-genome sequencing suggested relative uniformity in the Japanese black bear population until structuring occurred within the last 30 ka (Kishida et al., 2022). Furthermore, double-digest restriction-site-associated DNA sequencing of seven regional populations distributed across Honshu, the main island of Japan (Fig. S1), revealed low genetic differentiation among central populations but pronounced divergence and low heterozygosity in peripheral regions (Ohnishi et al., 2026). In addition, natal dispersal in Japanese black bears has been suggested to be male-biased, with males tending to disperse farther from their natal areas than females (Ohnishi and Osawa, 2014; Takayama et al., 2023). Such sex-biased dispersal can strongly influence population demography and genetic structure (Bohonak, 1999; Clobert et al., 2009). A fine-scale study reported contrasting patterns of genetic structure between mitochondrial and nuclear markers in Japanese black bears, consistent with sex-biased dispersal (Koido et al., 2026). Collectively, these findings highlight the importance of integrating evidence across spatial and temporal scales while accounting for sex-biased dispersal and differences in modes of inheritance among genetic markers when interpreting population genetic structure.

Although recent genomic advances have greatly improved our understanding of the evolutionary history and broad-scale population structure of black bears (Kishida et al., 2022; Ohnishi et al., 2026), fine-scale nuclear genetic structure and connectivity across their distribution range remain poorly characterized. Beyond reconstructing population structure, understanding the contemporary genetic status of local populations through multiple complementary perspectives is essential, as each genetic indicator captures different aspects of population history. Gene diversity reflects within-population variation, shaped by the combined effects of demographic history, genetic drift, and gene flow, whereas effective population size (*N*_e_) provides insights into recent demographic processes and resilience to genetic drift (Waples, 2006). Genetic contribution, measured as the loss of allelic richness or gene diversity following population removal (Petit et al., 1998; Caballero and Toro, 2002), identifies populations of evolutionary and conservation value. Although genetic diversity and *N*_e_ are frequently assessed simultaneously (Miller and Waits, 2003; Turnock et al., 2025; Delaire et al., 2026), studies integrating multiple indicators, including genetic contribution, remain relatively scarce. Combining these complementary indicators provides a more comprehensive assessment of regional genetic variation and the conservation significance of local populations.

To comprehensively assess the evolutionary history and population genetic structure of Japanese black bears, we compiled a nationwide dataset of nuclear microsatellite genotypes from more than 1,800 individuals, alongside mitochondrial DNA variation. Using these data, we addressed the following objectives: (i) to characterize broad-scale genetic structure across the distribution range of Japanese black bears; (ii) to investigate the demographic history underlying contemporary population structure; and (iii) to evaluate regional variation in genetic diversity, effective population size, and genetic contribution to elucidate the evolutionary and conservation significance of local populations.

## Materials and Methods

### Sample collection and genetic experiments

In total, we collected 1,857 muscle, blood, and hair samples from Japanese black bears across most of their range on Honshu and Shikoku. Muscle samples were obtained from culled individuals through population control programs. Blood samples were collected from individuals incidentally captured as bycatch or for research purposes and subsequently released. Hair samples were collected from incidentally captured individuals or via hair traps. Samples were collected between 1991 and 2025, many of which were included in previous studies (Ohnishi et al., 2007, 2009, 2019, 2026; Yamamoto et al., 2012; Uno et al., 2015).

Genomic DNA was extracted from tissue and blood samples MagExtractor (TOYOBO Co., Ltd., Osaka, Japan) or the DNeasy Blood & Tissue Kit (QIAGEN K.K., Tokyo, Japan), and from hair samples using the ISOHAIR kit (Nippon Gene Co., Ltd., Tokyo, Japan) or the DNeasy Blood & Tissue Kit. The genotypes at 16 microsatellite loci (G1A, G1D, G10B, G10J, G10O, G10L, G10M, G10P, G10X, MSUT-1, MSUT-2, MSUT-6, MSUT-7, UarMU05, UarMU23, and UarMU50) were determined for all bears by polymerase chain reaction, following established protocols (Paetkau et al., 1995; Taberlet et al., 1997; Paetkau et al., 1998; Kitahara et al., 2000). A highly variable region of the mtDNA control region and its 5′-flanking region (approximately 700 bp, ranging from 702 to 706 bp) were sequenced as described by Ohnishi et al. (2009).

### Mitochondrial genetic structure

#### Haplotype distribution and network

mtDNA haplotype spatial distributions were visualized using QGIS (version 3.8.3). Relationships among mtDNA haplotypes were inferred using a Neighbor-Net network constructed in SplitsTree4 (Huson and Bryant, 2006) with the default algorithm.

#### Mismatch distribution

Mismatch distribution analysis was performed to infer the demographic history of Japanese black bears. Large, stable populations typically exhibit bimodal mismatch distributions, whereas expanding populations typically show a high proportion of individuals with identical haplotypes, resulting in zero sequence mismatches (Rogers and Harpending, 1992). We calculated pairwise nucleotide differences among mtDNA sequences and visualized mismatch distributions using R version 4.2.1 (R Core Team, 2021) and the *pegas* package (Paradis, 2010). To statistically evaluate demographic signals, we estimated sudden expansion parameters and conducted goodness-of-fit tests using the sum of squared deviations (SSD) and Harpending’s raggedness index in Arlequin version 3.5 (Excoffier and Lischer, 2010). Confidence intervals for expansion parameters and test statistics were obtained through 1,000 coalescent bootstrap replicates.

### Nuclear genetic structure

#### Tests for Hardy–Weinberg equilibrium and linkage disequilibrium and null alleles

Exact tests for deviations from Hardy–Weinberg equilibrium (HWE) and linkage disequilibrium (LD) between all locus pairs were conducted within regional sampling groups using the R package genepop v.1.2.14, which provides access to GENEPOP functionality within R (Rousset, 2008). *P*-values for both HWE and LD tests were estimated using a Markov chain method with 1,000 dememorization steps, 500 batches, and 1,000 iterations per batch. Potential genotyping errors, including null alleles, were assessed for each population using Micro-Checker and FreeNA (van Oosterhout et al., 2004; Chapuis and Estoup, 2007).

#### Population structure and definition

Nuclear genetic structure was analyzed for 1,857 individuals covering most of the species’ distribution range in Japan. The Bayesian clustering software STRUCTURE v.2.3.4 (Pritchard et al., 2000; Falush et al., 2003; Hubisz et al., 2009) was used under an admixture model with correlated allele frequencies (Falush et al., 2003). The number of clusters (*K*) was set from 1 to 20, with 25 independent runs per *K*. Each run consisted of 80,000 Markov Chain Monte Carlo (MCMC) iterations following a burn-in of 20,000 iterations. To examine finer-scale genetic structure within groups exhibiting similar ancestry in the nationwide analysis, we performed separate STRUCTURE analyses for two subsets: individuals assigned to Populations (Pops) 14–15 and those assigned to Pops 17–19 (population definitions are provided in the Results section). For each subset, *K* ranged from 1 to 5, with 15 independent runs per *K*. Each run consisted of 10,000 MCMC iterations following a burn-in of 10,000 iterations. For both nationwide and regional analyses, the log-likelihood values of the data (LnP[D]) were evaluated using STRUCTURE Harvester (Earl and von Holdt, 2012). Multimodality among runs and clustering consistency were assessed using the CLUMPAK server (Kopelman et al., 2015).

To define populations for subsequent analyses, 16 major genetic clusters at *K* = 16 inferred by the STRUCTURE analysis were initially used (see Results section, *K* = 16). Individuals with membership coefficients ≥ 60% were generally grouped according to their predominant cluster. Geographically isolated groups within the same cluster and geographically coherent groups of admixed individuals were each treated as distinct analytical populations. The resulting population definitions are described in the Results section.

### Genetic differentiation among populations

Genetic differentiation among the 19 local populations was quantified by calculating *F*_ST_ (Weir and Cockerham, 1984) and its standardized value *F*′_ST_, which ranges from 0 to 1 (Meirmans and Hedrick, 2011), using GenAlEx v.6.5 (Peakall and Smouse, 2012). Genetic relationships among the 19 local populations were further examined using a neighbor-joining (NJ) tree based on Nei’s *D*_A_ genetic distance (Nei et al., 1983), generated using Populations v.1.2.30 beta (Langella, 2007) and visualized in GenGIS v.2 (Parks et al., 2013).

### Geographic resistance

To evaluate potential geographic resistance and spatial variation in gene flow, we used the estimated effective migration surfaces (EEMS) method, which identifies deviations in genetic similarity from expectations under isolation by distance and visualizes spatial patterns of effective migration rates (Petkova et al., 2016). EEMS does not require environmental variables and can thus be evaluated independently of hypothesis-driven resistance surface approaches. Analyses were conducted using 16 microsatellite loci. The number of demes was set to 200, 600, and 1,000, and five independent simulations were runs for each deme configuration. Each run consisted of 1 × 10^6^ burn-in Markov chain Monte Carlo (MCMC) iterations, followed by 1 × 10^7^ MCMC iterations, with samples thinned every 50,000 iterations. The results from the five independent runs were combined and visualized using the rEEMSplots2 package in R (https://github.com/dipetkov/reemsplots2).

### Genetic diversity and demographic analyses

Within-population genetic variation in each of the 19 local populations was evaluated by calculating gene diversity (Nei, 1987), allelic richness (*A*_R_) corrected for sample size differences (El Mousadik and Petit, 1996), and the fixation index (*F*_IS_) using FSTAT v.2.9.3 (Goudet, 1995). *N*_e_ was estimated for each of the 19 local populations from single-sample genotype data using the LD method implemented in NeEstimator v2.1 (Waples and Do, 2008; Do et al., 2014). Given that the datasets comprised mixed-age cohorts collected over multiple years rather than single-cohort samples, LD-based estimates were interpreted as contemporary *N*_e_ (Waples et al., 2014). To avoid upward bias, rare alleles were excluded using the *P*_crit_ function (Waples and Do, 2010). All estimates were based on the full set of 16 microsatellite loci after rare-allele filtering, and confidence intervals were determined using a parametric approach.

Recent population bottlenecks (Cornuet and Luikart, 1996) were evaluated for each of the 19 local populations using heterozygosity excess tests under the two-phase mutation model (TPM; DiRienzo et al., 1994), implemented in INEST v.2.3 (Chybicki and Burczyk, 2009). Statistical significance was assessed using Wilcoxon signed-rank tests (Piry et al., 1999) with 1,000,000 permutations, using the INEST.

To evaluate the relative importance of each population to the overall genetic diversity across Japan, we assessed the relative contribution of each of the 19 local populations to the overall gene and allelic diversity in the Japanese black bear population using Metapop2 (López-Cortegano et al., 2019). Population contributions were estimated by recalculating allelic diversity within subpopulations (AS) and heterozygosity within subpopulations (HS), allelic diversity between subpopulations (DA) and Nei’s genetic distance (DG), and total allelic diversity (AT) and total heterozygosity (HT) after sequentially removing each population.

### Sex-specific patterns of spatial genetic structure

To evaluate sex-biased dispersal as a factor influencing population structure and connectivity across Japan, we conducted individual-based spatial autocorrelation analyses using both nuclear microsatellite and mitochondrial DNA data. Analyses were performed separately for all individuals, males, and females with known sex using nuclear microsatellite genotypes and mitochondrial haplotype data. Multilocus genetic distances between individuals were calculated, and spatial autocorrelation coefficients (*r*) were estimated for each 100-km distance class, as described by Smouse and Peakall (1999). The statistical significance of autocorrelation coefficients and 95% confidence intervals (CIs) under the null hypothesis of no spatial genetic structure were assessed using 999 permutations. To compare the spatial genetic structure among datasets, heterogeneity tests following the method by Smouse et al. (2008) were performed for both individual distance classes and entire correlograms using single-distance (*t²*) and multidistance (*ω*) class statistics. Pairwise comparisons were performed among all nuclear and mitochondrial datasets (all individuals, males, and females). All analyses were conducted using GenAlEx v.6.5 (Peakall and Smouse, 2012).

## Results

### Mitochondrial genetic structure

#### Haplotype distribution and network

In total, 1,052 individuals yielded successful mtDNA control region sequences (approximately 700 bp), from which 63 haplotypes were identified and their distributions visualized (Fig. 1a). This dataset incorporated sequences from two previous studies (Ishibashi and Saitoh, 2004; Ohnishi et al., 2009). Following Ohnishi et al. (2009), we excluded the T-repeat region, which resulted in the merging of certain haplotypes reported by Ishibashi and Saitoh (2004), such as UtCR-04 and UtCR-05 into UtCR-03. From the 63 haplotypes, 46 variable sites were identified. Neighbor-Net analysis revealed three major mitochondrial lineages in Japanese black bear populations: eastern, western, and southern (Fig. 1b).

**Fig. 1.**
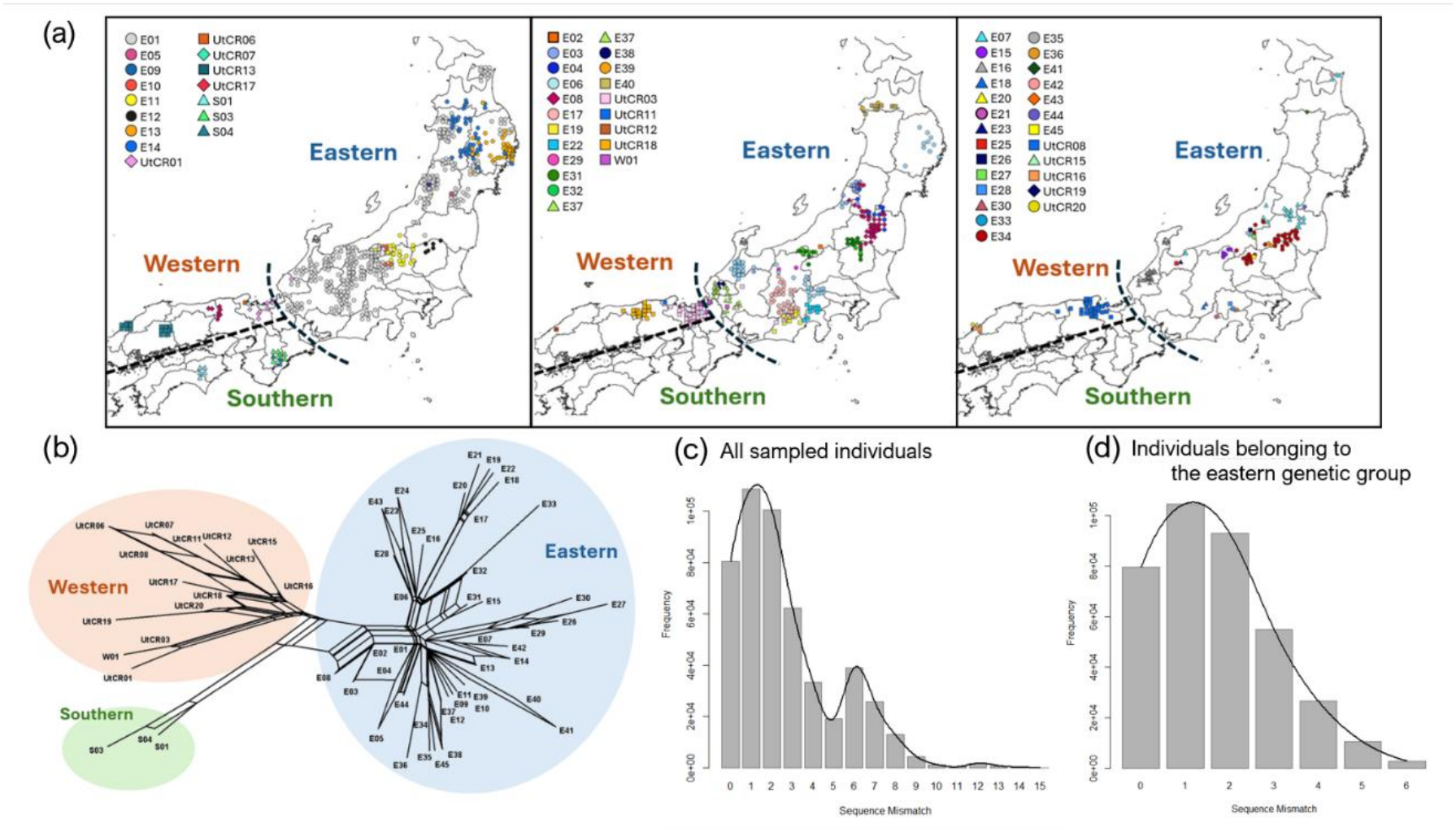
Mitochondrial genetic structure of Asian black bear populations in Japan. (a) Geographic distribution of mitochondrial DNA (mtDNA) haplotypes across the Japanese Archipelago. Colors indicate major mitochondrial genetic groups (eastern, western, and southern). Dashed lines represent approximate boundaries among the groups. (b) Neighbor-Net network of mtDNA haplotypes constructed using SplitsTree4. Each node represents a haplotype, and branch lengths are proportional to genetic differences among haplotypes. (c) Mismatch distribution based on all sampled individuals. (d) Mismatch distribution for individuals belonging to the eastern mitochondrial genetic group. Histograms indicate observed frequencies of pairwise sequence differences, and black curves depict the fitted distributions.

The haplotype UtCR-E01 was detected in 376 of the 1,052 samples, with a distribution extending from central Honshu to the northernmost tip of the island, east of Lake Biwa (Fig. 1a). UtCR-E06 also exhibited a broad geographic range (Fig. 1a), whereas most other haplotypes were restricted to local areas. Western haplotypes UtCR-01 to UtCR-03 and UtCR-06 to UtCR-20 formed two distinct sub-clusters. UtCR-W01 also clustered with UtCR-01 to UtCR-03 and was distributed in the northernmost part of the area west of Lake Biwa (Fig. 1a). Southern haplotypes UtCR-S01 to UtCR-S04 formed a distinct mitochondrial lineage. Reanalysis confirmed that the haplotype previously designated as UtCR-S02 by Ohnishi et al. (2009) was identical to UtCR-S01 in the present study.

### Mismatch distribution

The mismatch distribution for all individuals (UtCR-E01–E45, UtCR-01–20, UtCR-W01, and UtCR-S01–04) exhibited the highest frequency at 1–2 mismatches, followed by a sharp decline with increasing number of mismatches. Furthermore, a distinct secondary peak was observed at approximately 6 mismatches (Fig. 1c). In contrast, while the mismatch distribution for the eastern haplotypes alone (UtCR-E01–E45) from the continuous range also peaked at 1–2 mismatches with a subsequent sharp decline, it lacked a secondary peak (Fig. 1d). Arlequin-based goodness-of-fit tests indicated that the eastern group was highly consistent with the sudden expansion model (SSD = 0.00233, *P* = 0.758; raggedness = 0.0113, *P* = 0.863). These results suggest a close match between the observed distribution and the model expectation, consistent with a recent demographic expansion.

### Nuclear genetic structure

#### Quality control of microsatellite loci

Our final dataset consisted of 1,857 bears genotyped at 16 loci. The average number of alleles was 12.2 (range, 8–22) (Table S1). Although significant LD was detected for several locus pairs in certain populations, the inconsistent combinations across populations suggest that the observed LD likely reflects population structure rather than physical linkage. All loci consistently showed no evidence of null alleles in the populations. Thus, all were retained for subsequent analyses, as none met the criteria for exclusion based on the HWE, LD, or null allele test results.

### Population structure and definition

STRUCTURE analysis based on 1,857 individuals revealed the highest mean Ln *P*(*D*) at *K* = 18 (Fig. S2). No additional cluster clearly dominated within individuals at *K* > 16 (Fig. S3). Therefore, *K* = 16 was selected for subsequent analyses and population definitions. Hierarchical patterns of genetic subdivision across different *K* values are shown in Fig. 2. At *K* = 2, genetic differentiation emerged around the intermontane valleys along the eastern side of the Japanese Alps (Fig. S1), a high-elevation mountain range in central Honshu. The ancestry component predominant in western Japan (cls2) was also present in the eastern part of northernmost Honshu, including the Kitakami region, where individuals showed admixed ancestry (Fig. 2). At *K* = 3, differentiation was detected in regions similar to those identified at *K* = 2, whereas northernmost Honshu formed an independent cluster. At *K* = 4, the populations in northernmost Honshu were further subdivided into two groups corresponding to the Kitakami mountain region (Pacific side) and the inland areas (Ou mountain range) (Fig. 2). At *K* = 5, western Japan was subdivided around Lake Biwa, and at *K* = 6, the westernmost Honshu and Shikoku populations formed a distinct cluster west of Lake Biwa. At *K* = 16, multiple genetic clusters were detected across Japan, including several clusters associated with basin regions between major mountain ranges (Fig. S4).

**Fig. 2.**
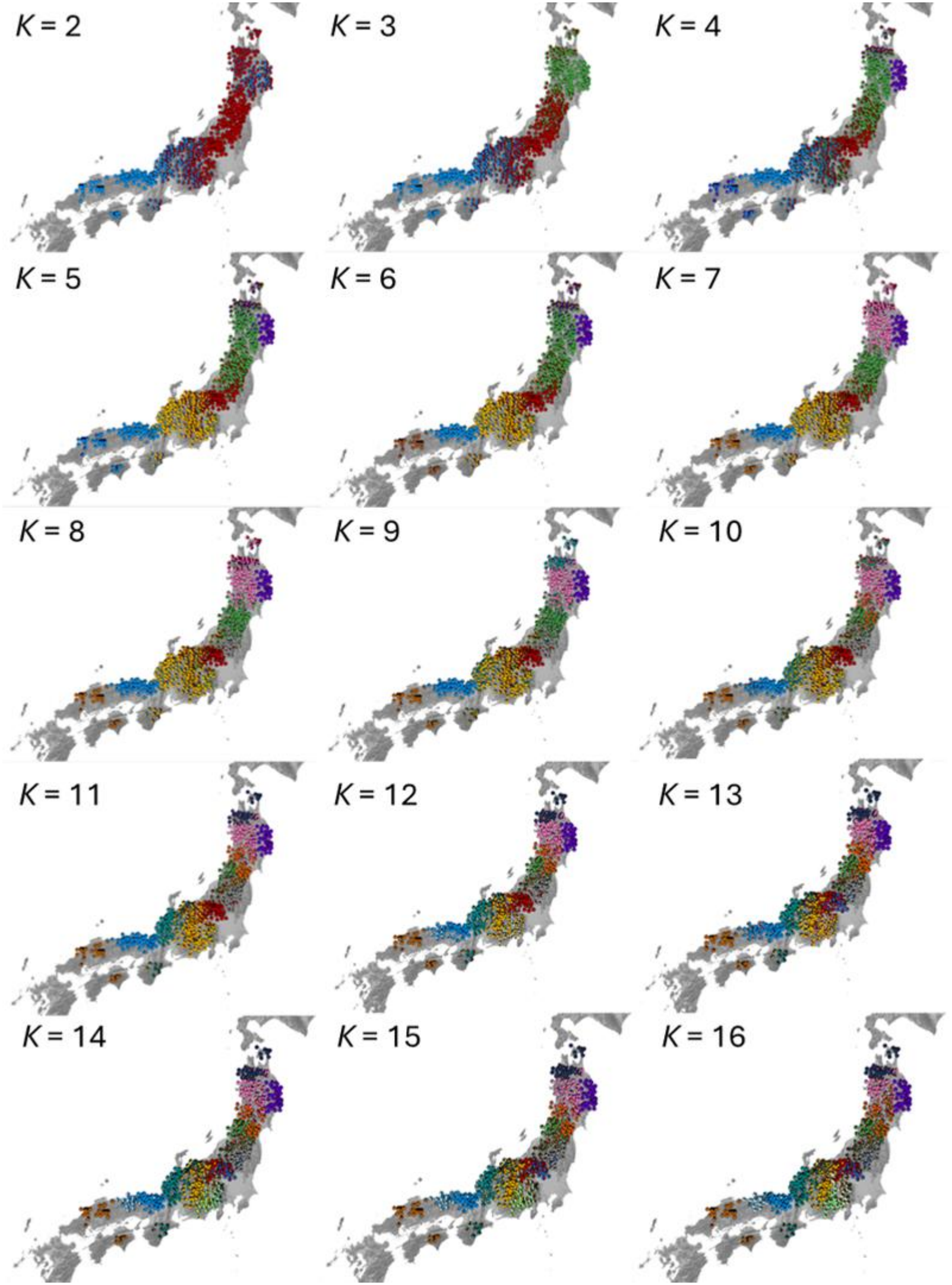
Geographic distribution of genetic clusters of Asian black bears across the Japanese Archipelago inferred from nuclear DNA (microsatellite) data using STRUCTURE analysis for *K* = 2–16. Each point represents an individual, and colors indicate cluster membership at each *K* value. Colors correspond to those in Fig. S3 and were kept consistent across *K* values to illustrate hierarchical subdivision. At *K* = 16, clusters were numbered Cls1–Cls16 from north to south for subsequent analyses (Fig. S4).

Based on *K* = 16 cluster membership and geographic distribution, we defined 19 local populations for subsequent analyses (Figs. 2–3). Individuals with membership coefficients ≥ 0.60 were generally assigned to their predominant cluster. This initial classification was refined to account for geographic separation and spatially coherent groups of admixed individuals.

**Fig. 3.**
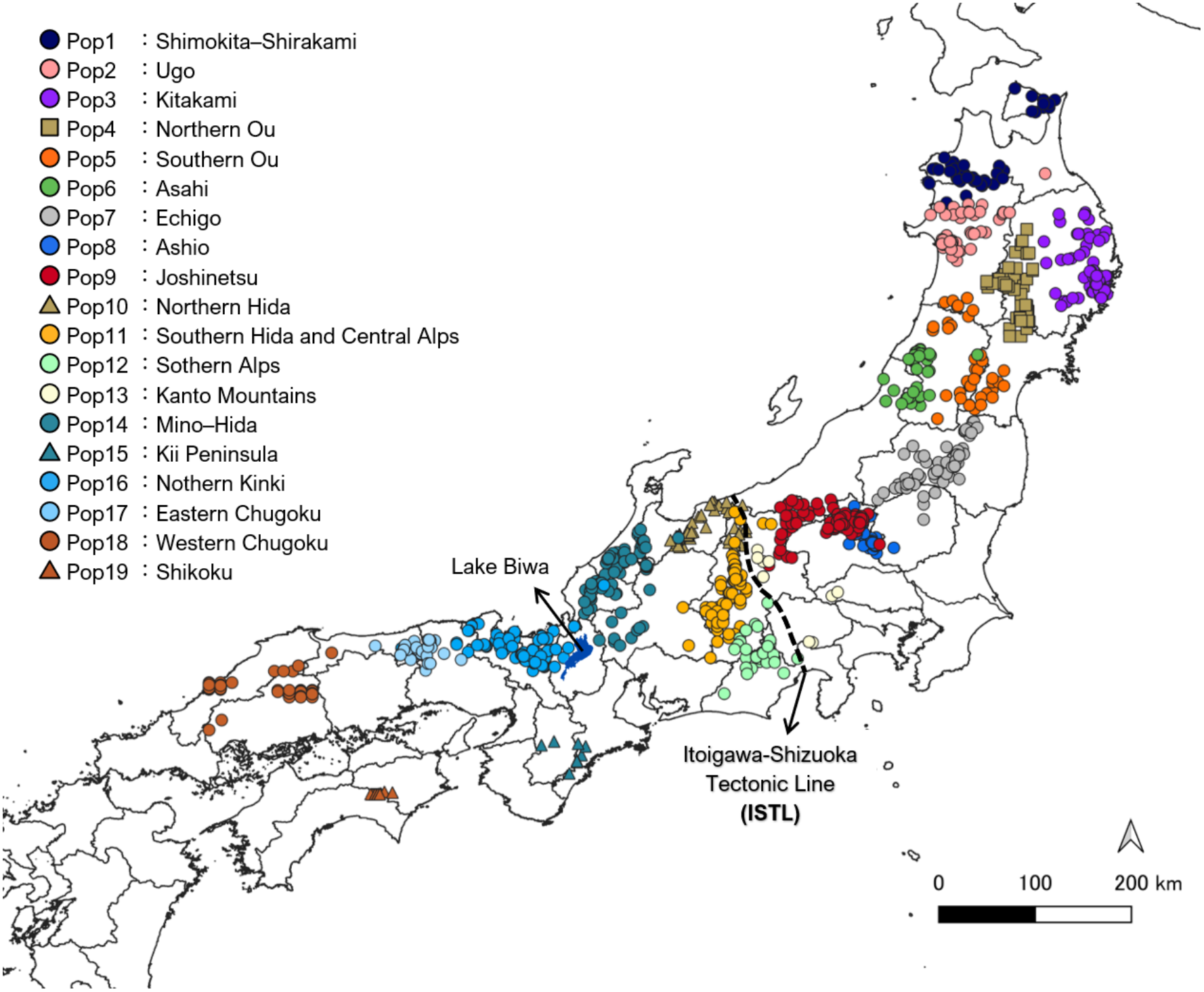
Geographic distribution of the 19 genetic populations of Asian black bears in the Japanese Archipelago, as identified by STRUCTURE analysis. Colored symbols denote sampling locations assigned to each genetic population (Pop 1–Pop 19) based on individual cluster membership and geographic distribution.

Cluster 13 was the predominant ancestry component in two geographically distinct groups. Individuals from the Hida–Mino region with membership coefficients ≥ 0.60 for Cluster 13 were defined as Pop 14, while the geographically isolated, admixed group on the Kii Peninsula was defined as Pop 15. Similarly, Cluster 16 consisted of individuals with membership coefficients ≥ 0.60 found in two geographically separated regions and was divided into Pop 18 (western Chugoku) and Pop 19 (Shikoku). Admixed individuals associated with Cluster 4 generally had membership coefficients < 0.60 but formed two geographically distinct groups, which were defined as Pops 4 and 10. The resulting 19 populations were numbered from northeast to southwest (Fig. 3).

Regional STRUCTURE analyses confirmed finer-scale geographic subdivision within Pops 14–15 and Pops 17–19. In the analysis of Pops 14–15, the Kii Peninsula population (Pop 15) formed a geographically distinct group from Pop 14 at *K* = 3 (Fig. S5). The analysis of Pops 17–19 differentiated Shikoku (Pop 19) from western Chugoku (Pop 18) at *K* = 3 (Fig. S6).

### Genetic differentiation among populations

This study defined 19 genetic populations across the Japanese Archipelago based on STRUCTURE cluster membership and geographic distribution (Fig. 3; see the Methods section for details). Genetic differentiation among the 19 populations was relatively high, with *F*_ST_ and *F’*_ST_ values of 0.135 and 0.359, respectively (Table S2). The midpoint-rooted NJ tree showed a clear separation between populations located east (Pops 1–14) and west (Pops 15–19) of Lake Biwa (Fig. 4a), broadly consistent with the east–west pattern observed in the mtDNA lineages. Within the eastern populations (Pops 1–14), those distributed along the basin regions on the eastern side of the Japanese Alps formed a distinct group (Pops 1–9, 13), corresponding to the primary subdivision detected at *K* = 2 in the STRUCTURE analysis (Figs. 4 and S4). This group further subdivided into two regional subgroups, corresponding to the cls1 and cls3 distributions at *K* = 3, with the boundary broadly coinciding with the northernmost part of Honshu (Figs. 4 and S4). Unlike the mtDNA lineage distribution, Pop 19 (Shikoku) did not cluster with Pop 15 (Kii Peninsula) but was more closely associated with Pop 18 (Western Chugoku, Fig. 4).

**Fig. 4.**
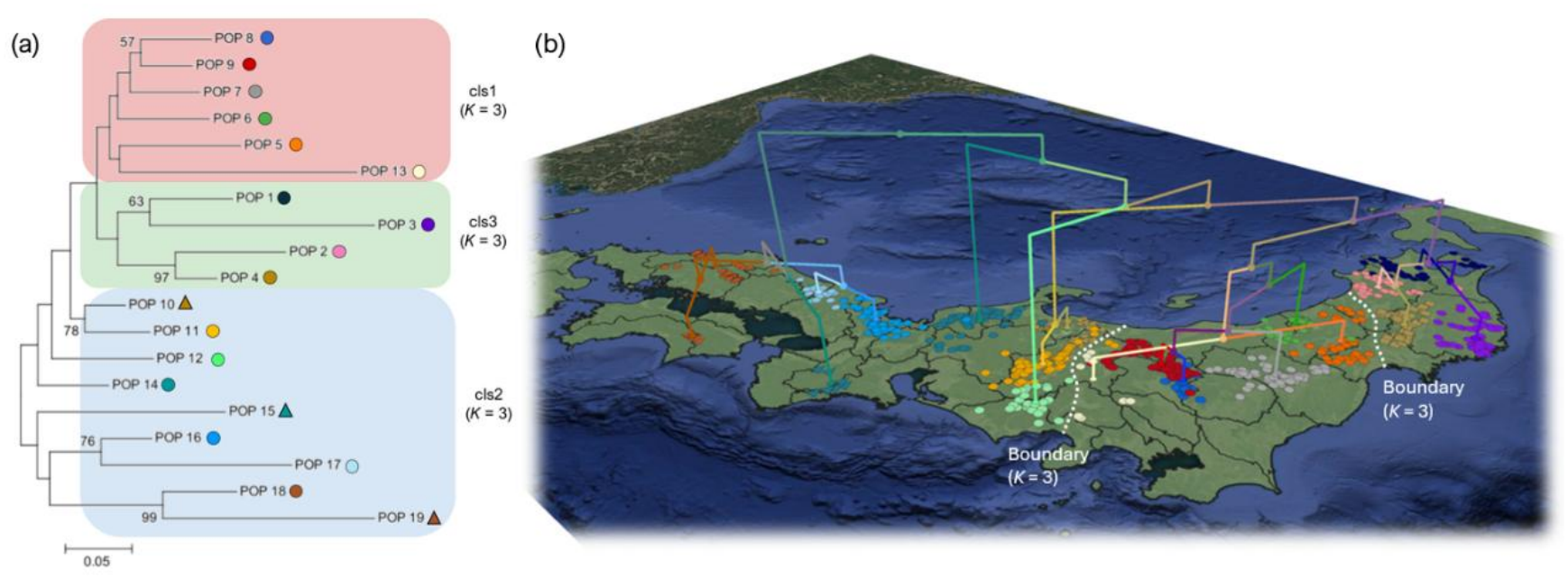
(a) Midpoint-rooted neighbor-joining tree based on Nei’s genetic distance (*D*_A_) genetic distances among populations. Branch lengths represent genetic divergence, and node values indicate bootstrap support. Only bootstrap values ≥ 50 are shown. (b) Geographic projection of phylogenetic relationships among populations. Colors correspond to population assignments, and branches represent relationships constrained by sampling locations. Dashed lines delineate boundaries among genetic clusters inferred at *K* = 3.

### Potential geographic resistance

EEMS analysis identified spatial variations in effective migration rates across the Japanese Archipelago, highlighting several distinct geographic barriers to gene flow that generally align with the distributions of the STRUCTURE clusters (Fig. 5). Notably, a high-intensity migration resistance (log(m) < −1.5, indicated by orange regions) was detected in the Kanto Plain of Central Honshu, rather than directly along the Japanese Alps (Fig. S1), where only a mild reduction in migration rates was observed (white or light orange, Fig. 5). Additional significant barriers to gene flow were clearly visible around Lake Biwa in the midwestern part of Honshu and the northernmost part of Honshu. A distinct resistance zone of low migration rates was positioned around the western side of Lake Biwa, separating central Honshu populations from western and southern ones (Pops 15–19). In northernmost Honshu, a continuous migration corridor (light blue) was evident along the eastern coast, contrasting with relatively continuous zones of restricted migration (orange) in the inland areas, resulting in a fragmented distribution of migration corridors (Fig. 5).

**Fig. 5.**
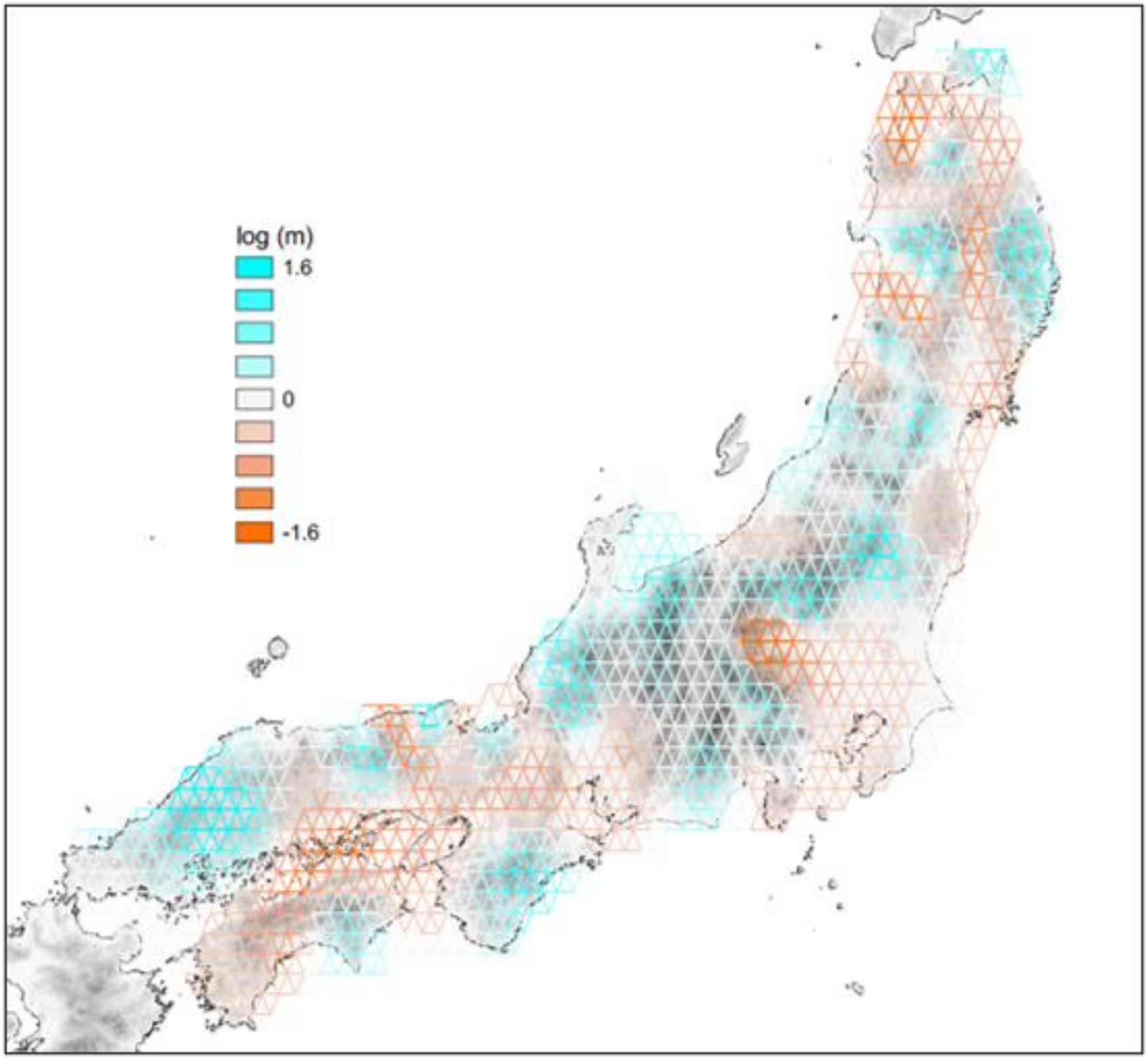
Estimated effective migration surface for Asian black bears in Japan, inferred using estimated effective migration surfaces. Line colors represent relative effective migration rates averaged across five independent runs, with blue and orange indicating higher and lower rates, respectively. The grayscale background represents elevation, with darker shading indicating higher elevations.

### Genetic diversity, effective population size, and bottleneck

The mean *A*_R_ across the 19 populations was 3.67 (range, 2.46–4.66; Table S3, Fig. 6a). Geographically peripheral populations located in northernmost Honshu and western Japan exhibited relatively lower values, particularly in Pop 3 (Kitakami) and western populations (Pops 17–19). In contrast, populations around Central Honshu (Pops 8–11) exhibited higher *A*_R_ (Fig. 6a). The mean gene diversity was 0.607 (range, 0.491–0.693; Table S3). Gene diversity was strongly and positively associated with *A*_R_ across populations (Pearson’s *r* = 0.94, *P* < 0.0001).

**Fig. 6.**
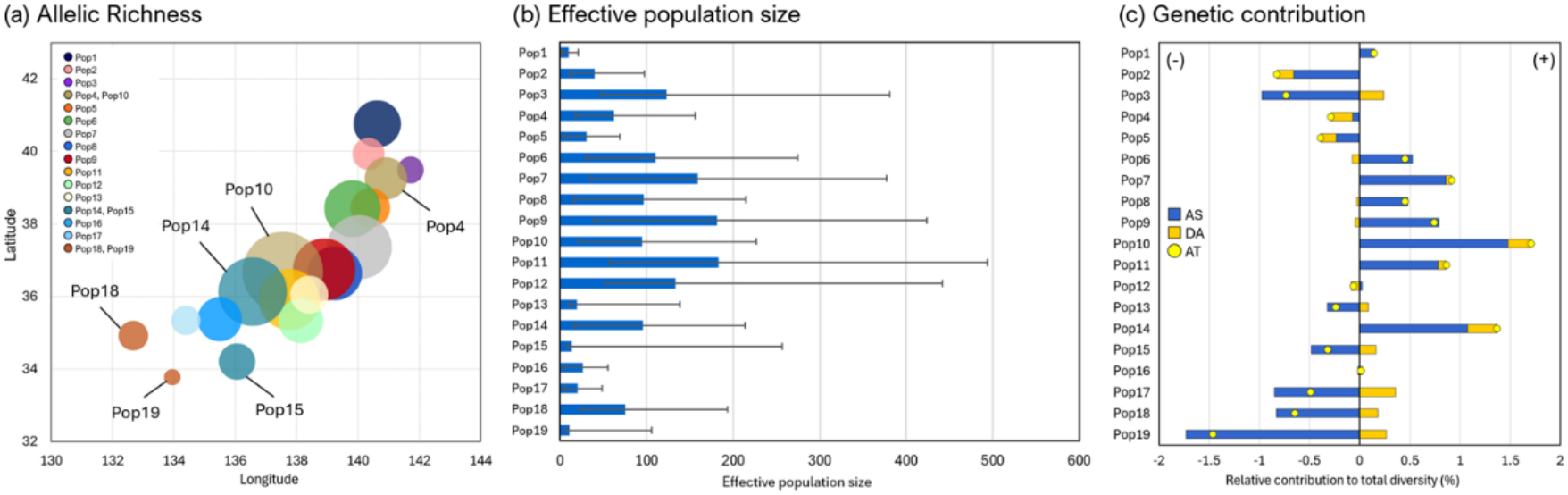
Genetic diversity and population genetic indices for the 19 genetic populations. (a) Allelic richness of each population. Circle size represents relative allelic richness, and circle positions correspond to the approximate geographic locations of populations. (b) Effective population size (LD*N*_e_) estimated for each population. Error bars indicate 95% confidence intervals. (c) Relative genetic contribution of each population estimated from within-subpopulation allelic diversity (AS), between-subpopulation allelic diversity (DA), and total allelic diversity (AT). Positive values indicate higher conservation contribution, whereas negative values indicate lower relative contribution.

All 19 populations yielded estimates of effective population size (*N*_e_) with 95% CIs (Table S3; Fig. 6b). *N*_e_ estimates ranged from 9.7 to 182.9. Particularly low values (<30) were observed in Pop 1 (Shimokita-Shirakami), Pop 13 (Kanto Mountains), Pops 15–17 (Kii Peninsula, Northern Kinki and Eastern Chugoku), and Pop 19 (Shikoku). In contrast, Pop 7 (Echigo), Pop 9 (Joshinetsu), and Pop 11 (Southern Hida and Central Alps) exhibited relatively large *N*_e_ values (>150). In general, populations with larger *N*_e_ tended to show wider 95% CIs. Notably, Pop 15 (Kii Peninsula) was an exception, displaying a comparatively wide CI despite a low point estimate of median *N*_e_. For the other populations, the relationship between *N*_e_ magnitude and CI width was largely consistent. With the exception of Pop 13, the central Honshu populations generally tended to maintain larger effective population sizes (Fig. 6b).

Analysis of *A*_R_ revealed that central Honshu populations (Pops 7–14, excluding Pops 12 [Southern Alps] and 13 [Kanto Mountains]) and Pop 6 (Asahi) in northernmost Honshu positively contributed to AT, exhibiting higher AT values than the other populations. Except in Pops 10 (Northern Hida) and 14 (Mino-Hida), these positive contributions were driven primarily by high AS values, reflecting within-population *A*_R_ rather than unique alleles. In contrast, several peripheral populations, including northern Pops 2–3 and western Pops 17–19, exhibited negative contributions to total allelic diversity, with Pop 19 (Shikoku) showing the lowest negative value at −1.47% (Table S4). However, some fragmented populations with negative AT values (Pop 3 and Pops 17–19) exhibited positive contributions to between-population allelic diversity (DA), reflecting differences in allelic composition among populations (Fig. 6c).

The bottleneck test under the two-phase mutation model revealed significant signals of recent bottlenecks in several populations (Table S5). The M-ratio test (Z-score) indicated significant bottleneck signals in nearly all populations, except Pop 7 (Echigo). In contrast, the heterozygosity excess test (Z-score) detected significant signals only in Pop 6 (Asahi) and the western peripheral populations (Pops 17–19). Notably, Pops 17–19 provided particularly robust evidence of recent bottlenecks, as all four test statistics (Z-scores and Wilcoxon tests for both methods) were significant (*P* < 0.05).

### Sex-biased differences in spatial genetic structure

For biparentally inherited nuclear DNA, significant positive spatial autocorrelation was detected in the first distance class (0–100 km) in all three datasets (all individuals, males only, and females only; *P* < 0.05). For maternally inherited mtDNA, significant positive spatial autocorrelation was detected in the first two distance classes (0–100 and 100–200 km) in all three datasets (*P* < 0.05). The *ω* statistic was significant for each of the six correlograms, each comprising eight distance classes, indicating significant spatial genetic structure in all six datasets.

In multigroup testing, *t*^2^ criteria were significant for the first distance class (0–100 km) in all dataset pairs (*P* = 0.001; Table S6, Fig. S8). The spatial autocorrelation coefficient (*r*) among the six populations was significantly higher in the following order: mtDNA-females (Mt_F), mtDNA-all (Mt_all), mtDNA-males (Mt_M), nDNA-females (Nu_F), nDNA-all (Nu_all), and nDNA-males (Nu_M) (*P* < 0.05). In particular, the *t*^2^ criteria between all nuclear-based and mitochondrial-based populations were significant. For instance, the value of the spatial autocorrelation coefficient (*r*) was significantly higher in the mitochondrial-based population than in the nuclear-based population within the first 0–200 km. At distances >200 km, mtDNA-based datasets showed lower spatial autocorrelation coefficients than nDNA-based datasets (*P* < 0.05).

## Discussion

### Long-term isolation and low genetic diversity in Japanese black bears

The Japanese black bear lineage originated from colonization of the Japanese Archipelago from the Eurasian continent during the Middle Pleistocene (approximately 600–400 ka), followed by long-term isolation (Dobson and Kawamura, 1998; Wu et al., 2015). Our M-ratio Z-tests detected significant signatures of population bottlenecks in 18 of the 19 populations (Table S5), suggesting that population contractions were widespread within the Japanese lineage. Although these tests cannot infer the timing of population reductions or directly link them to colonization, the results align with demographic reconstructions based on genome-wide single nucleotide polymorphism data, which indicate a long-term decline in *N*_e_, with an initial reduction continuing until around 200 ka, followed by further declines during the Last Glacial Maximum and more recent periods (Ohnishi et al., 2026). Consistent with this demographic history, recent whole-genome analyses show that Japanese black bears possess remarkably low genomic heterozygosity compared with many other bear populations and large carnivores worldwide (Kishida et al., 2022). Although direct cross-study comparisons of genetic diversity should be interpreted with caution due to differences in genetic markers used, the mean expected heterozygosity was 0.76 for Asian black bears (*U. thibetanus thibetanus*) in Nepal (Kadariya et al., 2018) and 0.763 for American black bear (*U. americanus*) populations (Puckett et al., 2014). In contrast, the mean expected heterozygosity in our study was 0.607, lower than in other black bear (sub)species. These consistently low diversity and small *N*_e_ (in detail, see below) of Japanese black bears likely reflect founder effects associated with the initial colonization event, compounded by subsequent long-term isolation and population contractions. Similar reductions in genetic diversity relative to continental populations have also been reported in Japanese macaques (Ito et al., 2021) and Japanese birch (*Betula*) species (Tsuda et al., 2017), suggesting that colonization-driven founder effects have influenced multiple forest-associated taxa in Japan.

### Mitochondrial phylogeography and range expansion

The major mitochondrial phylogeographic break around Lake Biwa may indicate the combined influence of regional topography and glacial environmental shifts on population connectivity. As reported by Ohnishi et al. (2009), this discontinuity lies approximately 100 km east of the boundaries between major mitochondrial lineages identified in Japanese macaques (Kawamoto et al., 2007), Japanese wild boar (Watanobe et al., 2003), and sika deer (Nagata et al., 1999), suggesting that these species have responded differently to regional biogeographic processes. The Lake Biwa basin, formed between 2 and 0.5 Ma, is bordered by mountain ranges and active faults (Uemura and Taishi, 1990). These topographic features may have constrained black bear habitat distribution and dispersal routes.

Climatic oscillations may have further affected connectivity across the region. Fossil pollen records from Lake Biwa indicate that prevailing cold, dry conditions during major glacial periods over the last several hundred thousand years favored Pinaceae-dominated forests (e.g., *Picea*, *Tsuga,* and *Pinus*) extending across both inland and Japan Sea coastal regions (Hayashi et al., 2017). Similarly, vegetation reconstructions for the Last Glacial Maximum (LGM) indicate that temperate conifer forests dominated the Lake Biwa region, whereas mixed temperate conifer–deciduous broad-leaved forests persisted only in limited areas along the Sea of Japan coast (Tsukada, 1985). The expansion of coniferous forests and contraction of deciduous broad-leaved ones during cold periods may have reduced food availability and habitat connectivity for black bears, thereby promoting or maintaining population isolation around Lake Biwa. Thus, regional topography and repeated forest distribution shifts likely jointly contributed to the establishment and persistence of distinct mitochondrial lineages.

The high frequency and broad geographic distribution of haplotype UtCR-E01 within the eastern lineage, together with a unimodal mismatch distribution, suggest a rapid range expansion from central toward northernmost Honshu (Fig. 1d). Following the expansion, numerous regionally restricted haplotypes differing by only one or a few nucleotide substitutions from UtCR-E01 suggest subsequent local differentiation. This expansion pattern likely aligns with the postglacial northward expansion of Japanese black bears proposed by Ohnishi et al. (2009). The expansion of cool-temperate deciduous forests, particularly those dominated by beech (*Fagus crenata*) and deciduous oaks (e.g., *Quercus crispula*), may have facilitated this process by increasing habitat availability and connectivity. However, as the present mitochondrial data do not establish the timing of expansion, its association with post-LGM warming or earlier glacial periods remains hypothetical.

An alternative, potentially complementary explanation involves changes in interspecific competition. Wu et al. (2015) proposed that Japanese black bears expanded following the decline and extinction of brown bears (*U. arctos*) on Honshu during the late Pleistocene, according to palaeoecological studies (Kawamura et al. 1991, 2007; Dobson and Kawamura 1998). While forest expansion and reduced competition with brown bears may have driven black bear population growth and range expansion, the present data cannot establish their relative importance. Collectively, our results are consistent with a history of regional mitochondrial lineage divergence and persistence, followed by demographic and geographic expansion within the eastern lineage, potentially influenced by changes in both forest distribution and the mammalian community.

### Nuclear genetic structure and landscape connectivity

The primary genetic subdivision identified by STRUCTURE was broadly associated with the intermontane basins on the eastern side of the Japanese Alps, along the Itoigawa–Shizuoka Tectonic Line (ISTL), a major geological boundary in central Honshu (Figs. 4b and S4). This region, located along the western margin of the Fossa Magna, features complex mountainous terrain, basins, and lowlands. The steep elevational gradients, climatic contrasts, and heavy winter snowfall of the Japanese Alps may have influenced the distribution and connectivity of forest habitats during repeated glacial–interglacial cycles, contributing to the observed nuclear differentiation (Fig. S1). Similar east–west genetic breaks have been reported in deciduous oaks (e.g., *Q. crispula* and *Q. serrata*) and the oak-associated beetle *Platypus quercivorus* (Okaura et al., 2007; Shoda-Kagaya et al., 2010; Onosato et al., 2021). Because deciduous oak forests provide important habitat and food resources for black bears, these broadly concordant geographic patterns suggest that bears and other forest-associated taxa may have experienced shared shifts in forest distribution and connectivity.

Beyond this primary subdivision associated with the ISTL, our analyses revealed hierarchical regional genetic structure across Japan, up to *K* = 16 (Fig. 2, S4). This hierarchical pattern indicates that population differentiation occurs across multiple spatial scales, from broad regional divisions to more localized populations, potentially reflecting regional variation in environmental conditions and landscape features. Further regional analyses revealed geographic subdivision that was less apparent at the nationwide scale. An analysis restricted to Pops 14–15 distinguished the Kii Peninsula population (Pop 15) at *K* = 3 (Fig. S5), while an analysis restricted to Pops 17–19 distinguished Shikoku (Pop 19) from western Chugoku (Pop 18) at *K* = 3 (Fig. S6).

Genetic cluster boundaries corresponded broadly to lowlands and basins separating forested mountain ranges, including areas now occupied by human settlements and agriculture. Consistent with this, EEMS identified reduced effective migration across several of these lowland and basin regions, while higher effective migration rates were inferred in high-elevation mountain areas (Fig. 5). Previous studies have similarly identified urban and agricultural landscapes as potential barriers to gene flow in Japanese black bears (Ohnishi et al., 2019). Similar patterns in American black bears show that roads and other anthropogenic features reduce connectivity by increasing dispersal resistance and human–bear interactions (Cushman et al., 2006; Short Bull et al., 2011; Draheim et al., 2021). Collectively, these findings suggest that landscape heterogeneity and human activities jointly shape spatial variation in genetic connectivity.

However, the primary subdivision identified by STRUCTURE did not correspond to the lowest effective migration rates inferred by EEMS. Although STRUCTURE placed the primary cluster boundary in the Japanese Alps–ISTL region, EEMS did not identify this region as a pronounced barrier to effective migration (Fig. 5). This discrepancy may partly reflect the distinct model assumptions and spatial representations of the two approaches. Whereas STRUCTURE identifies clusters based on individual ancestry coefficients without incorporating any spatial information, EEMS models spatial variation in genetic differentiation under a stepping-stone migration model between neighboring demes (Petkova et al., 2016). Thus, these approaches may emphasize different aspects and spatial scales of genetic structure. Despite these differences, EEMS detected reduced effective migration around Lake Biwa, across the northern part of the Kii Peninsula, and between Shikoku Island and the Chugoku region of Honshu (Fig. 5). These regions broadly align with the geographic boundaries of both nuclear genetic clusters and mitochondrial haplotypes. Thus, despite differences between mitochondrial and nuclear genetic structure and evidence of sex-biased gene flow (see below), the EEMS results highlighted geographic features that influence both marker systems. Genetic structure also changed gradually within apparently continuous mountain ranges, such as the transition between Clusters 8 and 9 (Fig. 2). Thus, regional differentiation may arise from both discrete landscape barriers and more gradual processes driven by isolation by distance and topographic complexity.

Another notable finding was the consistent regional genetic structure observed within northern Honshu at *K* = 2–4, which may reflect the persistence of cool-temperate forest during the LGM. Population genetics studies of cool-temperate forest trees indicate that suitable forest habitats persisted locally in the mountains of northernmost Honshu (e.g., Kitakami Mountain, corresponding to Pop 3) throughout the LGM (Tsuda and Ide 2005, Tsuda et al., 2015). Such habitat stability may have promoted the long-term persistence and subsequent differentiation of regional bear populations. Indeed, Pop 3, corresponding to the Kitakami Mountains, exhibited an independent genetic cluster at *K* = 4, showed significant bottleneck signals based on the M-ratio test, and appeared isolated in the EEMS analysis. Moreover, the southern area of the mountains was dominated by mtDNA haplotype UtCR-E13 (Fig. 1) (Ohnishi et al. 2009). Thus, as Ohnishi et al. (2009) discussed, the Kitakami Mountains population may represent a relic lineage that survived during the LGM or earlier glacial periods in this northern area. This hypothesis is supported not only by population genetics studies of cool-temperate birch trees but also by paleoecological evidence, including pollen fossils of deciduous oaks from the LGM in this area (Tsukada, 1983) and genetic data indicating northern persistence of *Q. crispula* (Ohsawa et al., 2011).

### Mitochondrial–nuclear discordance and sex-biased gene flow

The major mitochondrial genetic discontinuity occurred around Lake Biwa, whereas the primary subdivision inferred by STRUCTURE aligned with the Japanese Alps–ISTL region. Nevertheless, nuclear differentiation around Lake Biwa was evident at *K* = 5 and constituted a major division in the neighbor-joining tree (Figs. 2 and 4). Conversely, the distribution boundaries of some local mitochondrial haplotypes roughly corresponded to the ISTL. Thus, the two marker systems revealed partially concordant geographic patterns, although the relative prominence of regional boundaries varied by marker and analytical approach. These discrepancies may stem from incomplete lineage sorting retaining ancestral polymorphism or from differences in gene flow associated with distinct modes of inheritance (Tsuda and Ide, 2010; Ito et al., 2021). The contrasting patterns observed between mitochondrial and nuclear markers provide important insights into the temporal processes underlying population differentiation (Toews and Brelsford, 2012). The stronger spatial genetic structure detected in mtDNA than in nuclear markers is consistent with female philopatry and male-biased dispersal in Japanese black bears (Ohnishi et al., 2011; Takayama et al., 2023). Spatial autocorrelation analyses further support this interpretation, with significant positive correlations extending over greater distances for mtDNA than for nuclear DNA (Figs. S7 and S8). Collectively, these findings indicate that the present-day genetic structure of Japanese black bears has been shaped by the interaction of historical and cotemporally demographic processes, landscape resistance, and sex-biased dispersal.

A notable example involved Pop 19 on Shikoku Island. Although this population shared the southern mitochondrial lineage with Pop 15 on the Kii Peninsula, it exhibited greater nuclear genetic similarity to Pop 18 in western Chugoku, as indicated by Nei’s *D*_A_ and their assignment to the same cluster in the nationwide STRUCTURE analysis at *K* = 16 (Figs. 1–2 and 4). Nevertheless, an analysis restricted to Pops 17–19 distinguished Shikoku from western Chugoku at *K* = 3, revealing finer-scale differentiation within the shared nationwide cluster (Fig. S6). The nuclear similarity between these populations may reflect historical connectivity between Shikoku and western Honshu during periods of lower Quaternary sea levels. Male-mediated gene flow could have increased nuclear genetic similarity, while limited female dispersal maintained distinct mitochondrial lineages. Alternatively, this pattern may reflect the retention of ancestral genetic variation. The current data do not allow these hypotheses to be distinguished. Together, these findings indicate that mitochondrial and nuclear markers capture overlapping but distinct aspects of population history and connectivity, highlighting the importance of integrating both marker systems when interpreting regional genetic structure.

### Regional genetic variation and conservation implications

Populations in central Honshu generally exhibited relatively high genetic diversity and *N*_e_, whereas several northern and western peripheral populations showed lower values and stronger signatures of demographic decline (Fig. 6; Tables S3–S5). *N*_e_ estimates ranged from 9.7 to 182.9 across the 19 populations, overlapping with those reported for fragmented populations of American black bears (*N*_e_ = 3–49; Murphy et al., 2018) and grizzly bears (*N*_e_ = 5.6–15.4; Turnock et al., 2025) but were generally lower than those reported for well-connected European brown bear populations, often *N*_e_ > 200 (Skrbinšek et al., 2012). Nevertheless, these comparisons should be interpreted with caution because of differences in estimation methods, sampling designs, and the temporal scales represented. Several populations had low *N*_e_ estimates relative to proposed benchmarks for limiting short-term inbreeding risks (Jamieson and Allendorf, 2012; Frankham et al., 2014), highlighting regional variation in genetic vulnerability.

The relatively high genetic diversity and *N*_e_ observed in central Honshu suggest that mountainous regions on both sides of the ISTL may have supported long-term population persistence and served as refugial areas during climatic oscillations. In contrast, populations in northernmost Honshu (Pops 1–4) generally showed lower genetic diversity and *N*_e_, suggesting population contractions and isolation, potentially compounded by founder effects associated with postglacial range expansion in some regions. Western populations, particularly Pops 17–19, also exhibited low genetic diversity and small *N*_e_. All four bottleneck tests were significant for these populations, providing further evidence of demographic contraction. Shikoku (Pop 19) had a particularly small *N*_e_ estimate of 10.7 (95% CI: 3.0–95.6). Camera-trap surveys identified at least 25 individuals on Shikoku in 2025, with two additional individuals confirmed through a separate survey, indicating that the population remained restricted to a limited area (Shikoku Regional Forest Office, 2026). Although these counts do not directly estimate total *N*_e_, the restricted distribution, low genetic diversity, and small estimated *N*_e_ collectively underscore this population’s high conservation priority. Continued demographic and genetic monitoring will be crucial for assessing changes in population status and informing conservation efforts.

Conservation priorities should also consider the contribution of each population to overall genetic variation. Several populations with low genetic diversity, including Kitakami (Pop 3), eastern Chugoku (Pop 17), western Chugoku (Pop 18), and Shikoku (Pop 19), retained regionally distinctive genetic variation and private alleles. *A*_R_-based contribution analysis revealed that some populations with negative AT values nevertheless had positive DA values, demonstrating that low overall diversity does not necessarily imply a limited contribution to genetic uniqueness (Fig. 6c; Table S4). Conversely, central Honshu populations contributed substantially through their high within-population *A*_R_. These contrasting patterns indicate that conservation assessments based solely on genetic diversity or *N*_e_ may overlook important components of regional genetic variation. Thus, conservation strategies should address both demographic vulnerability and the maintenance of complementary genetic variation among populations. The nationwide microsatellite dataset provides a baseline for monitoring these components over time.

## Acknowledgements

We are grateful to the local governments and hunting associations for their assistance with sample collection in Aomori, Akita, Iwate, Yamagata, Miyagi, Fukushima, Tochigi, Yamanashi, Saitama, Gunma, Shizuoka, Nagano, Niigata, Gifu, Ishikawa, Toyama, Fukui, Shiga, Kyoto, Hyogo, Tottori, Hiroshima, Shimane, Nara, and Mie. We also thank the Shikoku Institute of Natural History for its assistance with sample collection. We gratefully acknowledge the late Yasuko Segawa for her support with sample curation and remember her contributions with appreciation. This study was supported by JSPS KAKENHI Grant Numbers 22H02370 and 25K02037 and by the Environment Research and Technology Development Fund (JPMEERF20254002), funded by the Ministry of the Environment, Japan, through the Environmental Restoration and Conservation Agency.

## Data Accessibility Statement

All mtDNA haplotype sequences have been deposited in the EMBL/GenBank/DDBJ Nucleotide Sequence Database (UtCR-01 to UtCR-20, AB101520 to AB101539; UtCR-E01 to UtCR-E38, AB441772 to AB441809; UtCR-E39 to UtCR-E42, AB618629 to AB618632; UtCR-E43 to UtCR-E45, AB859725 to AB859727; UtCR-S01 to UtCR-S04, AB441810 to AB441813; UtCR-W01, AB441814). The complete mtDNA haplotype assignments, microsatellite genotype data, and associated metadata have been deposited in the Dryad Digital Repository (DOI: https://doi.org/10.5061/dryad.xd2547f0c).

## Supporting Information

Additional supporting information is available in the online version of this article.

## Author Contributions

R.K., Y.T., and N.O. conceived and designed the study. R.K. performed the data analyses, interpreted the results, and wrote the original draft of the manuscript. Y.T. supervised the study and contributed to manuscript revision. N.O. contributed to sample collection, conducted the laboratory experiments, provided biological resources, and contributed to manuscript revision. All authors read and approved the final manuscript.

## Ethics Statement

This study used DNA samples derived from biological materials collected through legally authorized wildlife management activities and previous research projects. No animals were captured, handled, or euthanized specifically for this study. Accordingly, no additional institutional animal ethics approval was required.

## References

Avise, J. C. 2000. “Phylogeography: The History and Formation of Species.” *Cambridge, Massachusetts: Harvard University Press*. 10.2307/j.ctv1nzfgj7

Bohonak, A. J. 1999. “Dispersal, Gene Flow, and Population Structure.” The Quarterly Review of Biology 74: 21–45. 10.1086/392950

Caballero, A., and M. A. Toro. 2002. “Analysis of Genetic Diversity for the Management of Conserved Subdivided Populations.” Conservation Genetics 3: 289–299. 10.1023/A:1019956205473

Chapuis, M.-P., and A. Estoup. 2007. “Microsatellite Null Alleles and Estimation of Population Differentiation.” Molecular Biology and Evolution 24: 621–631. 10.1093/molbev/msl191

Chybicki, I. J., and J. Burczyk. 2009. “Simultaneous Estimation of Null Alleles and Inbreeding Coefficients.” Journal of Heredity 100: 106–113. 10.1093/jhered/esn088

Clobert, J., J.-F. Le Galliard, J. Cote, S. Meylan, and M. Massot. 2009. “Informed Dispersal, Heterogeneity in Animal Dispersal Syndromes and the Dynamics of Spatially Structured Populations.” Ecology Letters 12: 197–209. 10.1111/j.1461-0248.2008.01267.x

Cornuet, J. M., and G. Luikart. 1996. “Description and Power Analysis of Two Tests for Detecting Recent Population Bottlenecks From Allele Frequency Data.” Genetics 144: 2001–2014. 10.1093/genetics/144.4.2001

Cushman, S. A., K. S. McKelvey, J. Hayden, and M. K. Schwartz. 2006. “Gene Flow in Complex Landscapes: Testing Multiple Hypotheses with Causal Modeling.” The American Naturalist 168: 486–499. 10.1086/506974

Di Rienzo, A., A. C. Peterson, J. C. Garza, A. M. Valdes, M. Slatkin, and N. B. Freimer. 1994. “Mutational Processes of Simple-Sequence Repeat Loci in Human Populations.” Proceedings of the National Academy of Sciences of the United States of America 91: 3166–3170. 10.1073/pnas.91.8.3166

Delaire, T., P. Tixier, C. Guinet, E. Auguin, and A. Viricel. 2026. “Genetic Diversity and Effective Population Size of the Endangered Crozet Killer Whales.” Marine Mammal Science 42: e70059. 10.1111/mms.70059

Do, C., R. S. Waples, D. Peel, G. M. Macbeth, B. J. Tillett, and J. R. Ovenden. 2014. “NeEstimator v2: Re-Implementation of Software for the Estimation of Contemporary Effective Population Size (*N*_e_) from Genetic Data.” Molecular Ecology Resources 14: 209– 214. 10.1111/1755-0998.12157

Dobson, M., and Y. Kawamura. 1998. “Origin of the Japanese Land Mammal Fauna: Allocation of Extant Species to Historically-Based Categories.” The Quaternary Research (Daiyonki-Kenkyu) 37: 385–395. 10.4116/jaqua.37.385

Draheim, H. M., J. A. Moore, S. R. Winterstein, and K. T. Scribner. 2021. “Spatial Genetic Structure and Landscape Connectivity in Black Bears (*Ursus americanus*): Investigating the Significance of Using Different Land Cover Datasets and Classifications in Landscape Genetics Analyses.” Ecology and Evolution 11: 978–989. 10.1002/ece3.7111

Earl, D. A., and B. M. vonHoldt. 2012. “STRUCTURE HARVESTER: A Website and Program for Visualizing STRUCTURE Output and Implementing the Evanno Method.” Conservation Genetics Resources 4: 359–361. 10.1007/s12686-011-9548-7

El Mousadik, A., and R. J. Petit. 1996. “High Level of Genetic Differentiation for Allelic Richness among Populations of the Argan Tree [*Argania spinosa* (L.) Skeels] Endemic to Morocco.” Theoretical and Applied Genetics 92: 832–839. 10.1007/BF00221895

Excoffier, L., M. Foll, and R. J. Petit. 2009. “Genetic Consequences of Range Expansions.” Annual Review of Ecology, Evolution, and Systematics 40: 481–501. 10.1146/annurev.ecolsys.39.110707.173414

Excoffier, L., and H. E. Lischer. 2010. “Arlequin Suite ver 3.5: A New Series of Programs to Perform Population Genetics Analyses under Linux and Windows.” Molecular Ecology Resources 10: 564–567. 10.1111/j.1755-0998.2010.02847.x

Falush, D., M. Stephens, and J. K. Pritchard. 2003. “Inference of Population Structure Using Multilocus Genotype Data: Linked Loci and Correlated Allele Frequencies.” Genetics 164: 1567–1587. 10.1093/genetics/164.4.1567

Foll, M., and O. Gaggiotti. 2006. “Identifying the Environmental Factors That Determine the Genetic Structure of Populations.” Genetics 174: 875–891. 10.1534/genetics.106.059451

Frankham, R., J. D. Ballou, and D. A. Briscoe. 2017. “Genetic Management of Fragmented Animal and Plant Populations.” *Oxford:* *Oxford University Press*. 10.1093/oso/9780198783398.001.0001

Frankham, R., C. J. A. Bradshaw, and B. W. Brook. 2014. “Genetics in Conservation Management: Revised Recommendations for the 50/500 Rules, Red List Criteria and Population Viability Analyses.” Biological Conservation 170: 56–63. 10.1016/j.biocon.2013.12.036

Geffen, E., M. J. Anderson, and R. K. Wayne. 2004. “Climate and Habitat Barriers to Dispersal in the Highly Mobile Grey Wolf.” Molecular Ecology 13: 2481–2490. 10.1111/j.1365-294X.2004.02244.x

Goudet, J. 1995. “FSTAT (Version 1.2): A Computer Program to Calculate *F*-Statistics.” Journal of Heredity 86: 485–486. 10.1093/oxfordjournals.jhered.a111627

Greenwood, P. J. 1980. “Mating Systems, Philopatry and Dispersal in Birds and Mammals.” Animal Behaviour 28: 1140–1162. 10.1016/S0003-3472(80)80103-5

Hayashi, R., H. Takahara, Y. Inouchi, K. Takemura, and Y. Igarashi. 2017. “Vegetation and Endemic Tree Response to Orbital-Scale Climate Changes in the Japanese Archipelago During the Last Glacial–Interglacial Cycle Based on Pollen Records From Lake Biwa, Western Japan.” Review of Palaeobotany and Palynology 241: 85–97. 10.1016/j.revpalbo.2017.02.008

Hubisz, M. J., D. Falush, M. Stephens, and J. K. Pritchard. 2009. “Inferring Weak Population Structure with the Assistance of Sample Group Information.” Molecular Ecology Resources 9: 1322–1332. 10.1111/j.1755-0998.2009.02591.x

Huson, D. H., and D. Bryant. 2006. “Application of Phylogenetic Networks in Evolutionary Studies.” Molecular Biology and Evolution 23: 254–267. 10.1093/molbev/msj030

Ishibashi, Y., and T. Saitoh. 2004. “Phylogenetic Relationships Among Fragmented Asian Black Bear (*Ursus thibetanus*) Populations in Western Japan.” Conservation Genetics 5: 311–323. 10.1023/B:COGE.0000031147.14662.82

Ito, T., T. Hayakawa, N. Suzuki-Hashido, Y. Kawamoto, M. Hagihara, S. Hayaishi, H. Koda, and M. Tanaka. 2021. “Phylogeographic History of Japanese Macaques.” Journal of Biogeography 48: 1420–1431. 10.1111/jbi.14087

Jamieson, I. G., and F. W. Allendorf. 2012. “How Does the 50/500 Rule Apply to MVPs?” Trends in Ecology & Evolution 27: 578–584. 10.1016/j.tree.2012.07.001

Kadariya, R., M. Shimozuru, J. E. Maldonado, M. A. M. Moustafa, M. Sashika, and T. Tsubota. 2018. “High Genetic Diversity and Distinct Ancient Lineage of Asiatic Black Bears Revealed by Non-Invasive Surveys in the Annapurna Conservation Area, Nepal.” PLoS ONE 13: e0207662. 10.1371/journal.pone.0207662

Kawamoto, Y., T. Shotake, K. Nozawa, S. Kawamoto, K. Tomari, S. Kawai, K. Shirai, Y. Morimitsu, N. Takagi, H. Akaza, H. Fujii, K. Hagihara, K. Aizawa, S. Akachi, T. Oi, and S. Hayaishi. 2007. “Postglacial Population Expansion of Japanese Macaques (*Macaca fuscata*) Inferred from Mitochondrial DNA Phylogeography.” Primates 48: 27–40. 10.1007/s10329-006-0013-2

Kawamura, Y. 1991. “Quaternary Mammalian Faunas in the Japanese Islands.” The Quaternary Research (Daiyonki-Kenkyu) 30: 213–220. 10.4116/jaqua.30.213

Kawamura, Y. 2007. “Last Glacial and Holocene Land Mammals of the Japanese Islands: Their Fauna, Extinction and Immigration.” The Quaternary Research (Daiyonki-Kenkyu) 46: 171–177. 10.4116/jaqua.46.171

Kishida, T., M. Ohashi, and Y. Komatsu. 2022. “Genetic Diversity and Population History of the Japanese Black Bear (*Ursus thibetanus japonicus*) Based on the Genome-Wide Analyses.” Ecological Research 37: 647–657. 10.1111/1440-1703.12335

Kitahara, E., Y. Isagi, Y. Ishibashi, and T. Saitoh. 2000. “Polymorphic Microsatellite DNA Markers in the Asiatic Black Bear *Ursus thibetanus*.” Molecular Ecology 9: 1661–1662. 10.1046/j.1365-294x.2000.01030.x

Koido, R., M. Yagyu, A. Miyazawa, N. Ohnishi, M. Kuroe, and Y. Tsuda. 2026. “Local Genetic Diversity and Structure of Asian Black Bear, *Ursus thibetanus*, Populations in Nagano, Japan.” Mammal Study 51: 113–127. 10.3106/ms2025-0029

Kopelman, N. M., J. Mayzel, M. Jakobsson, N. A. Rosenberg, and I. Mayrose. 2015. “CLUMPAK: A Program for Identifying Clustering Modes and Packaging Population Structure Inferences Across *K*.” Molecular Ecology Resources 15: 1179–1191. 10.1111/1755-0998.12387

Langella, O. 2007. “Populations 1.2.30: Population Genetic Software (Individuals or Populations Distances, Phylogenetic Trees).” *CNRS*, UPR 9034.

Latch, E. K., D. M. Reding, J. R. Heffelfinger, C. H. Alcalá-Galván, and O. E. Rhodes, Jr. 2014. “Range-Wide Analysis of Genetic Structure in a Widespread, Highly Mobile Species (*Odocoileus hemionus*) Reveals the Importance of Historical Biogeography.” Molecular Ecology 23: 3171–3190. 10.1111/mec.12803

Lawson Handley, L. J., and N. Perrin. 2007. “Advances in Our Understanding of Mammalian Sex-Biased Dispersal.” Molecular Ecology 16: 1559–1578. 10.1111/j.1365-294X.2006.03152.x

Lessa, E. P., J. A. Cook, and J. L. Patton. 2003. “Genetic Footprints of Demographic Expansion in North America, but Not Amazonia, During the Late Quaternary.” Proceedings of the National Academy of Sciences 100: 10331–10334. 10.1073/pnas.1730921100

López-Cortegano, E., A. Pérez-Figueroa, and A. Caballero. 2019. “METAPOP2: Re-Implementation of Software for the Analysis and Management of Subdivided Populations Using Gene and Allelic Diversity.” Molecular Ecology Resources 19: 1095–1100. 10.1111/1755-0998.13011

Lukas, D., and T. Clutton-Brock. 2012. “Cooperative Breeding and Monogamy in Mammalian Societies.” Proceedings of the Royal Society B: Biological Sciences 279: 2151–2156. 10.1098/rspb.2011.2468

Mager, K. H., K. E. Colson, P. Groves, and K. J. Hundertmark. 2014. “Population Structure over a Broad Spatial Scale Driven by Nonanthropogenic Factors in a Wide-Ranging Migratory Mammal, Alaskan Caribou.” Molecular Ecology 23: 6045–6057. 10.1111/mec.12999

Meirmans, P. G., and P. W. Hedrick. 2011. “Assessing Population Structure: F_ST_ and Related Measures.” Molecular Ecology Resources 11: 5–18. 10.1111/j.1755-0998.2010.02927.x

Miller, C. R., and L. P. Waits. 2003. “The History of Effective Population Size and Genetic Diversity in the Yellowstone Grizzly (*Ursus arctos*): Implications for Conservation.” Proceedings of the National Academy of Sciences 100: 4334–4339. 10.1073/pnas.0734531100

Musiani, M., J. A. Leonard, H. D. Cluff, C. C. Gates, S. Mariani, P. C. Paquet, C. Vilà, and R. K. Wayne. 2007. “Differentiation of Tundra/Taiga and Boreal Coniferous Forest Wolves: Genetics, Coat Colour and Association With Migratory Caribou.” Molecular Ecology 16: 4149–4170. 10.1111/j.1365-294X.2007.03458.x

Nagata, J., R. Masuda, H. B. Tamate, S. Hamasaki, K. Ochiai, M. Asada, S. Tatsuzawa, K. Suda, H. Tado, and M. C. Yoshida. 1999. “Two Genetically Distinct Lineages of the Sika Deer, *Cervus nippon*, in Japanese Islands: Comparison of Mitochondrial D-Loop Region Sequences.” Molecular Phylogenetics and Evolution 13: 511–519. 10.1006/mpev.1999.0668

Nei, M., F. Tajima, and Y. Tateno. 1983. “Accuracy of Estimated Phylogenic Trees from Molecular Data.” Journal of Molecular Evolution 19: 153–170. 10.1007/BF02300753

Nei, M. 1987. “Molecular Evolutionary Genetics.” Columbia University Press.

Ohnishi, N., V. Guskov, S. Kato, R. Koido, K. Uchiyama, and Y. Tsuda. 2026. “Decrease in Effective Population Size After the Immigration of Asian Black Bears to Japan.” Ecological Research 41: e70029. 10.1111/1440-1703.70029

Ohnishi, N., and T. Osawa. 2014. “A Difference in the Genetic Distribution Pattern Between the Sexes in the Asian Black Bear.” Mammal Study 39: 11–16. 10.3106/041.039.0103

Ohnishi, N., T. Osawa, T. Yamamoto, and R. Uno. 2019. “Landscape Heterogeneity in Landform and Land Use Provides Functional Resistance to Gene Flow in Continuous Asian Black Bear Populations.” Ecology and Evolution 9: 4958–4968. 10.1002/ece3.5101

Ohnishi, N., T. Saitoh, Y. Ishibashi, and T. Oi. 2007. “Low Genetic Diversities in Isolated Populations of the Asian Black Bear (*Ursus thibetanus*) in Japan, in Comparison with Large Stable Populations.” Conservation Genetics 8: 1331–1337.

Ohnishi, N., R. Uno, Y. Ishibashi, M. Tamate, S. Oi, and T. Saitoh. 2009. “The Influence of Climatic Oscillations During the Quaternary Era on the Genetic Structure of Asian Black Bears in Japan.” Heredity 102: 579–589. 10.1038/hdy.2009.28

Ohsawa, T., Y. Tsuda, Y. Saito, and Y. Ide. 2011. “The Genetic Structure of *Quercus crispula* in Northeastern Japan as Revealed by Nuclear Simple Sequence Repeat Loci.” Journal of Plant Research 124: 645–654. 10.1007/s10265-010-0402-x

Okaura, T., D. Q. Nguyen, M. Ubukata, and K. Harada. 2007. “Phylogeographic Structure and Late Quaternary Population History of the Japanese Oak *Quercus mongolica* var. *crispula* and Related Species Revealed by Chloroplast DNA Variation.” Genes & Genetic Systems 82: 465–477. 10.1266/ggs.82.465

Onosato, K., T. Shitara, A. Matsumoto, A. Matsuo, Y. Suyama, and Y. Tsumura. 2021. “Contact Zone of Two Different Chloroplast Lineages and Genetic Guidelines for Seed Transfer in *Quercus serrata* and *Quercus crispula*.” Plant Species Biology 36: 72–83. 10.1111/1442-1984.12296

Paetkau, D., W. Calvert, I. Stirling, and C. Strobeck. 1995. “Microsatellite Analysis of Population Structure in Canadian Polar Bears.” Molecular Ecology 4: 347–354. 10.1111/j.1365-294X.1995.tb00227.x

Paetkau, D., L. P. Waits, P. L. Clarkson, L. Craighead, E. Vyse, R. Ward, and C. Strobeck. 1998. “Variation in Genetic Diversity across the Range of North American Brown Bears.” Conservation Biology 12: 418–429. 10.1111/j.1523-1739.1998.96457.x

Paradis, E. 2010. “*pegas*: An R Package for Population Genetics with an Integrated–Modular Approach.” Bioinformatics 26: 419–420. 10.1093/bioinformatics/btp696

Parks, D. H., T. Mankowski, S. Zangooei, M. S. Porter, D. G. Armanini, D. J. Baird, M. G. I. Langille, and R. G. Beiko. 2013. “GenGIS 2: Geospatial Analysis of Traditional and Genetic Biodiversity, with New Gradient Algorithms and an Extensible Plugin Framework.” PLoS ONE 8: e69885. 10.1371/journal.pone.0069885

Peakall, R., and P. E. Smouse. 2012. “GenAlEx 6.5: Genetic Analysis in Excel. Population Genetic Software for Teaching and Research—An Update.” Bioinformatics 28: 2537– 2539. 10.1093/bioinformatics/bts460

Petit, R. J., A. El Mousadik, and O. Pons. 1998. “Identifying Populations for Conservation on the Basis of Genetic Markers.” Conservation Biology 12: 844–855. 10.1046/j.1523-1739.1998.96489.x

Petkova, D., J. Novembre, and M. Stephens. 2016. “Visualizing Spatial Population Structure with Estimated Effective Migration Surfaces.” Nature Genetics 48: 94–100. 10.1038/ng.3464

Pilot, M., W. Jędrzejewski, V. E. Sidorovich, W. Meier-Augenstein, and A. R. Hoelzel. 2012. “Dietary Differentiation and the Evolution of Population Genetic Structure in a Highly Mobile Carnivore.” PLoS ONE 7: e39341. 10.1371/journal.pone.0039341

Piry, S., G. Luikart, and J.-M. Cornuet. 1999. “BOTTLENECK: A Computer Program for Detecting Recent Reductions in the Effective Size Using Allele Frequency Data.” Journal of Heredity 90: 502–503. 10.1093/jhered/90.4.502

Pritchard, J. K., M. Stephens, and P. Donnelly. 2000. “Inference of Population Structure Using Multilocus Genotype Data.” Genetics 155: 945–959. 10.1093/genetics/155.2.945

Puckett, E. E., T. V. Kristensen, C. M. Wilton, S. B. Lyda, K. V. Noyce, P. M. Holahan, D. M. Leslie Jr., J. Beringer, J. L. Belant, D. White Jr., and L. S. Eggert. 2014. “Influence of Drift and Admixture on Population Structure of American Black Bears (*Ursus americanus*) in the Central Interior Highlands, USA, 50 Years after Translocation.” Molecular Ecology 23: 2414–2427. 10.1111/mec.12748

R Core Team. 2021. “R: A Language and Environment for Statistical Computing.” R *Foundation for Statistical Computing*. https://www.R-project.org

Reding, D. M., A. M. Bronikowski, W. E. Johnson, and W. R. Clark. 2012. “Pleistocene and Ecological Effects on Continental-Scale Genetic Differentiation in the Bobcat (*Lynx rufus*).” Molecular Ecology 21: 3078–3093. 10.1111/j.1365-294X.2012.05595.x

Rogers, A. R., and H. Harpending. 1992. “Population Growth Makes Waves in the Distribution of Pairwise Genetic Differences.” Molecular Biology and Evolution 9: 552–569. 10.1093/oxfordjournals.molbev.a040744

Rousset, F. 2008. “Genepop’007: A Complete Re-Implementation of the Genepop Software for Windows and Linux.” Molecular Ecology Resources 8: 103–106. 10.1111/j.1471-8286.2007.01931.x

Rueness, E. K., P. E. Jorde, L. Hellborg, N. C. Stenseth, H. Ellegren, and K. S. Jakobsen. 2003. “Cryptic Population Structure in a Large, Mobile Mammalian Predator: The Scandinavian Lynx.” Molecular Ecology 12: 2623–2633. 10.1046/j.1365-294x.2003.01952.x

Servheen, C. 1990. “The status and conservation of the bears of the world.” Int Conf Bear Res and Manage Monogr Ser 2: 311–316.

Shikoku Regional Forest Office. 2026. “Results of the Asian Black Bear Survey in the Shikoku Mountains: Hashikko Project 2025.” Forestry Agency. [In Japanese].

Shoda-Kagaya, E., S. Saito, M. Okada, A. Nozaki, K. Nunokawa, and Y. Tsuda. 2010. “Genetic Structure of the Oak Wilt Vector Beetle *Platypus quercivorus*: Inferences Toward the Process of Damaged Area Expansion.” BMC Ecology 10: 21. 10.1186/1472-6785-10-21

Short Bull, R. A., S. A. Cushman, R. Mace, T. Chilton, K. C. Kendall, E. Landguth, M. K. Schwartz, K. McKelvey, F. W. Allendorf, and G. Luikart. 2011. “Why Replication is Important in Landscape Genetics: American Black Bear in the Rocky Mountains.” Molecular Ecology 20: 1092–1107. 10.1111/j.1365-294X.2010.04970.x

Skrbinšek, T., M. Jelenčič, L. Waits, I. Kos, K. Jerina, and P. Trontelj. 2012. “Monitoring the Effective Population Size of a Brown Bear (*Ursus arctos*) Population Using New Single-Sample Approaches.” Molecular Ecology 21: 862–875. 10.1111/j.1365-294X.2011.05436.x

Smouse, P. E., and R. Peakall. 1999. “Spatial Autocorrelation Analysis of Individual Multiallele and Multilocus Genetic Structure.” Heredity 82: 561–573. 10.1038/sj.hdy.6885180

Smouse, P. E., R. Peakall, and E. Gonzales. 2008. “A Heterogeneity Test for Fine-Scale Genetic Structure.” Molecular Ecology 17: 3389–3400. 10.1111/j.1365-294X.2008.03838.x

Taberlet, P., J.-J. Camarra, S. Griffin, E. Uhrès, O. Hanotte, L. P. Waits, C. Dubois-Paganon, T. Burke, and J. Bouvet. 1997. “Noninvasive Genetic Tracking of the Endangered Pyrenean Brown Bear Population.” Molecular Ecology 6: 869–876. 10.1111/j.1365-294X.1997.tb00141.x

Takayama, K., N. Ohnishi, A. Zedrosser, T. Anezaki, K. Tochigi, A. Inagaki, T. Naganuma, K. Yamazaki, and S. Koike. 2023. “Timing and Distance of Natal Dispersal in Asian Black Bears.” Journal of Mammalogy 104: 265–278. 10.1093/jmammal/gyac121

Tammeleht, E., J. Remm, M. Korsten, J. Davison, I. Tumanov, A. Saveljev, P. Männil, I. Kojola, and U. Saarma. 2010. “Genetic Structure in Large, Continuous Mammal Populations: The Example of Brown Bears in Northwestern Eurasia.” Molecular Ecology 19: 5359–5370. 10.1111/j.1365-294X.2010.04885.x

Toews, D. P. L., and A. Brelsford. 2012. “The Biogeography of Mitochondrial and Nuclear Discordance in Animals.” Molecular Ecology 21: 3907–3930. 10.1111/j.1365-294X.2012.05664.x

Tsukada, M. 1983. “Vegetation and Climate During the Last Glacial Maximum in Japan.” Quaternary Research 19: 212–235. 10.1016/0033-5894(83)90006-6

Tsukada, M. 1985. “Map of Vegetation during the Last Glacial Maximum in Japan.” Quaternary Research 23: 369–381. 10.1016/0033-5894(85)90041-9

Tsuda, Y., and Y. Ide. 2005. “Wide-Range Analysis of Genetic Structure of *Betula maximowicziana*, a Long-Lived Pioneer Tree Species and Noble Hardwood in the Cool Temperate Zone of Japan.” Molecular Ecology 14: 3925–3941. 10.1111/j.1365-294X.2005.02715.x

Tsuda, Y., and Y. Ide. 2010. “Chloroplast DNA Phylogeography of *Betula maximowicziana*, a Long-Lived Pioneer Tree Species and Noble Hardwood in Japan.” Journal of Plant Research 123: 343–353. 10.1007/s10265-009-0280-2

Tsuda, Y., K. Nakao, Y. Ide, and Y. Tsumura. 2015. “The Population Demography of *Betula maximowicziana*, a Cool-Temperate Tree Species in Japan, in Relation to the Last Glacial Period: Its Admixture-Like Genetic Structure Is the Result of Simple Population Splitting, Not Admixing.” Molecular Ecology 24: 1403–1418. 10.1111/mec.13123

Tsuda, Y., H. Sawada, T. Ohsawa, K. Nakao, H. Nishikawa, and Y. Ide. 2010. “Landscape Genetic Structure of *Betula maximowicziana* in the Chichibu Mountain Range, Central Japan.” Tree Genetics & Genomes 6: 377–387. 10.1007/s11295-009-0256-3

Tsuda, Y., V. Semerikov, F. Sebastiani, G. G. Vendramin, and M. Lascoux. 2017. “Multispecies Genetic Structure and Hybridization in the *Betula* Genus Across Eurasia.” Molecular Ecology 26: 589–605. 10.1111/mec.13885

Turnock, M. F., J. E. Teisberg, W. F. Kasworm, K. A. Kendall, S. C. Kingsley, and L. P. Waits. 2025. “Gene Flow Prevents Genetic Diversity Loss Despite Small Effective Population Size in Fragmented Grizzly Bear (*Ursus arctos*) Populations.” Conservation Genetics 26: 279–291. 10.1007/s10592-024-01683-1

Uemura, Y., and H. Taishi. 1990. “Active Tectonics of the Bottom of Lake Biwa and Development of Its Lake Basin, Southwest Japan.” *Geographical Review of Japan*, Series A 63: 722–740. 10.4157/grj1984a.63.11_722

Uno, R., T. Doko, N. Ohnishi, and H. B. Tamate. 2015. “Population Genetic Structure of the Asian Black Bear (*Ursus thibetanus*) within and Across Management Units in Northern Japan.” Mammal Study 40: 231–244. 10.3106/041.040.0404

van Oosterhout, C., W. F. Hutchinson, D. P. M. Wills, and P. Shipley. 2004. “Micro-checker: Software for Identifying and Correcting Genotyping Errors in Microsatellite Data.” Molecular Ecology Notes 4: 535–538. 10.1111/j.1471-8286.2004.00684.x

Yamamoto, T., T. Oka, N. Ohnishi, H. Tanaka, N. Takatsuto, and Y. Okumura. 2012. “Genetic Characterization of Northernmost Isolated Population of Asian Black Bear (*Ursus thibetanus*) in Japan.” Mammal Study 37: 85–91. 10.3106/041.037.0209

Waples, R. S. 2006. “A Bias Correction for Estimates of Effective Population Size Based on Linkage Disequilibrium at Unlinked Gene Loci.” Conservation Genetics 7: 167–184. 10.1007/s10592-005-9100-y

Waples, R. S., T. Antao, and G. Luikart. 2014. “Effects of Overlapping Generations on Linkage Disequilibrium Estimates of Effective Population Size.” Genetics 197: 769–780. 10.1093/genetics/114.164822

Waples, R. S., and C. Do. 2008. “LDNE: A Program for Estimating Effective Population Size from Data on Linkage Disequilibrium.” Molecular Ecology Resources 8: 753–756. 10.1111/j.1755-0998.2007.02061.x

Waples, R. S., and C. Do. 2010. “Linkage Disequilibrium Estimates of Contemporary *N*_e_ Using Highly Variable Genetic Markers: A Largely Untapped Resource for Applied Conservation and Evolution.” Evolutionary Applications 3: 244–262. 10.1111/j.1752-4571.2009.00104.x

Waples, R. S., and O. Gaggiotti. 2006. “INVITED REVIEW: What Is a Population? An Empirical Evaluation of Some Genetic Methods for Identifying the Number of Gene Pools and Their Degree of Connectivity.” Molecular Ecology 15: 1419–1439. 10.1111/j.1365-294X.2006.02890.x

Watanobe, T., N. Ishiguro, and M. Nakano. 2003. “Phylogeography and Population Structure of the Japanese Wild Boar *Sus scrofa leucomystax*: Mitochondrial DNA Variation.” Zoological Science 20: 1477–1489. 10.2108/zsj.20.1477

Weckworth, B. V., M. Musiani, A. D. McDevitt, M. Hebblewhite, and S. Mariani. 2012. “Reconstruction of Caribou Evolutionary History in Western North America and Its Implications for Conservation.” Molecular Ecology 21: 3610–3624. 10.1111/j.1365-294X.2012.05621.x

Weir, B. S., and C. C. Cockerham. 1984. “Estimating $F$-Statistics for the Analysis of Population Structure.” Evolution 38: 1358–1370. 10.1111/j.1558-5646.1984.tb05657.x

Wu, J., N. Kohno, S. Mano, Y. Fukumoto, H. Tanabe, M. Hasegawa, and M. Yasukochi. 2015. “Phylogeographic and Demographic Analysis of the Asian Black Bear (*Ursus thibetanus*) Based on Mitochondrial DNA.” PLoS ONE 10: e0136398. 10.1371/journal.pone.0136398

