## Supplementary Figures for "Wide-scale genetic structure, diversity, and connectivity of Asian black bears (*Ursus thibetanus*) across the range of the Japanese subspecies"

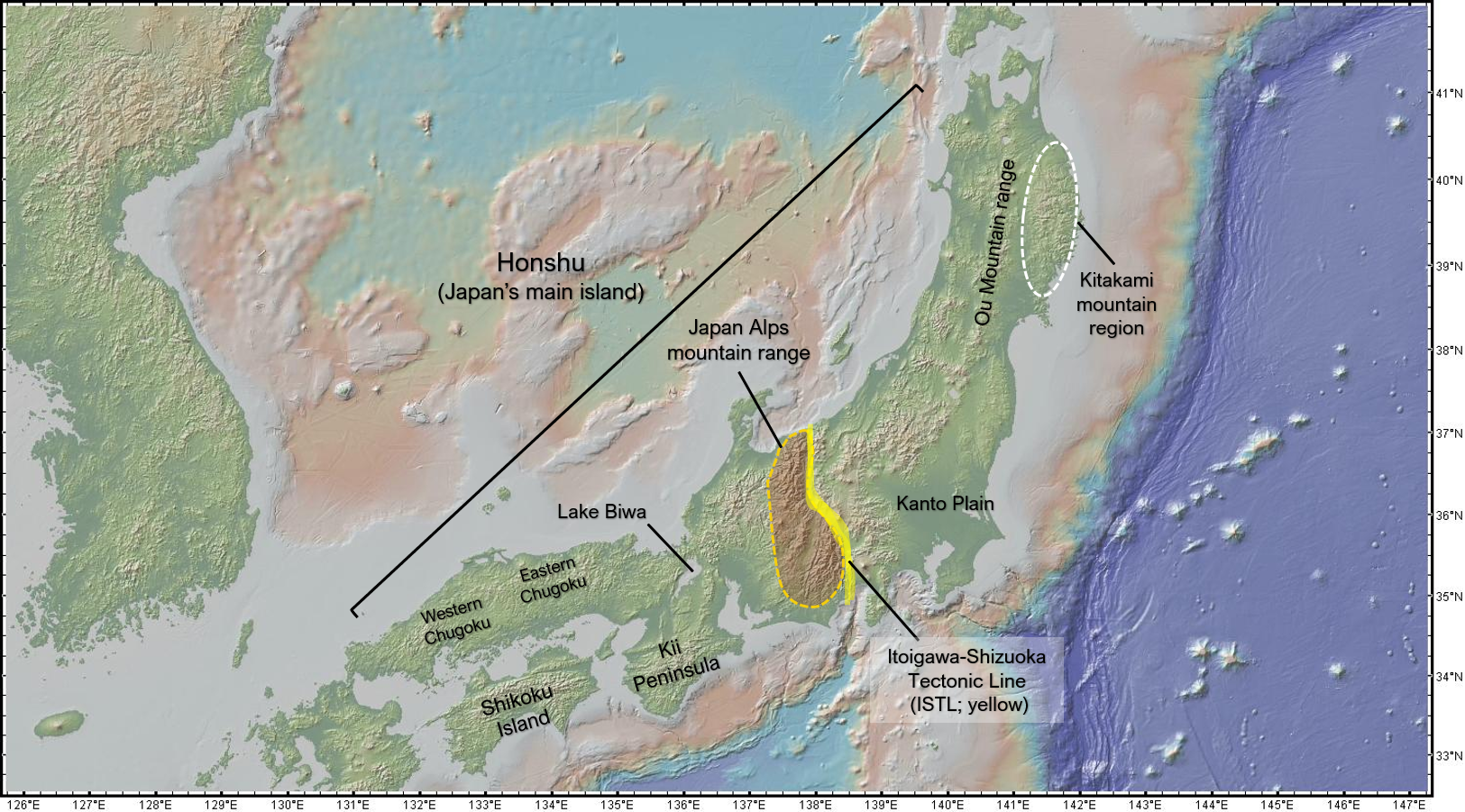

**Fig. S1.** Reference map showing the topography and major geographic features of Japan’s main island (Honshu) and Shikoku Island. Key landmarks (Japan Alps, ISTL, Lake Biwa, and the Kanto Plain) are indicated to illustrate regional context.

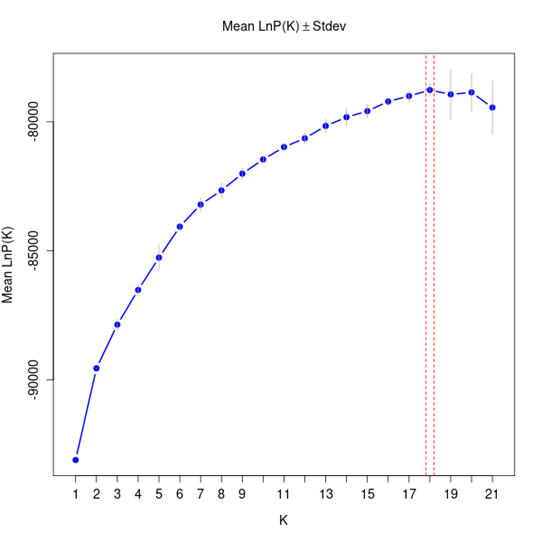

Fig. S2. Mean estimated posterior probability (LnP[D]) values, across replicate STRUCTURE runs for each tested number of genetic clusters (*K*). The mean was highest at (*K* = 18) among the values tested.

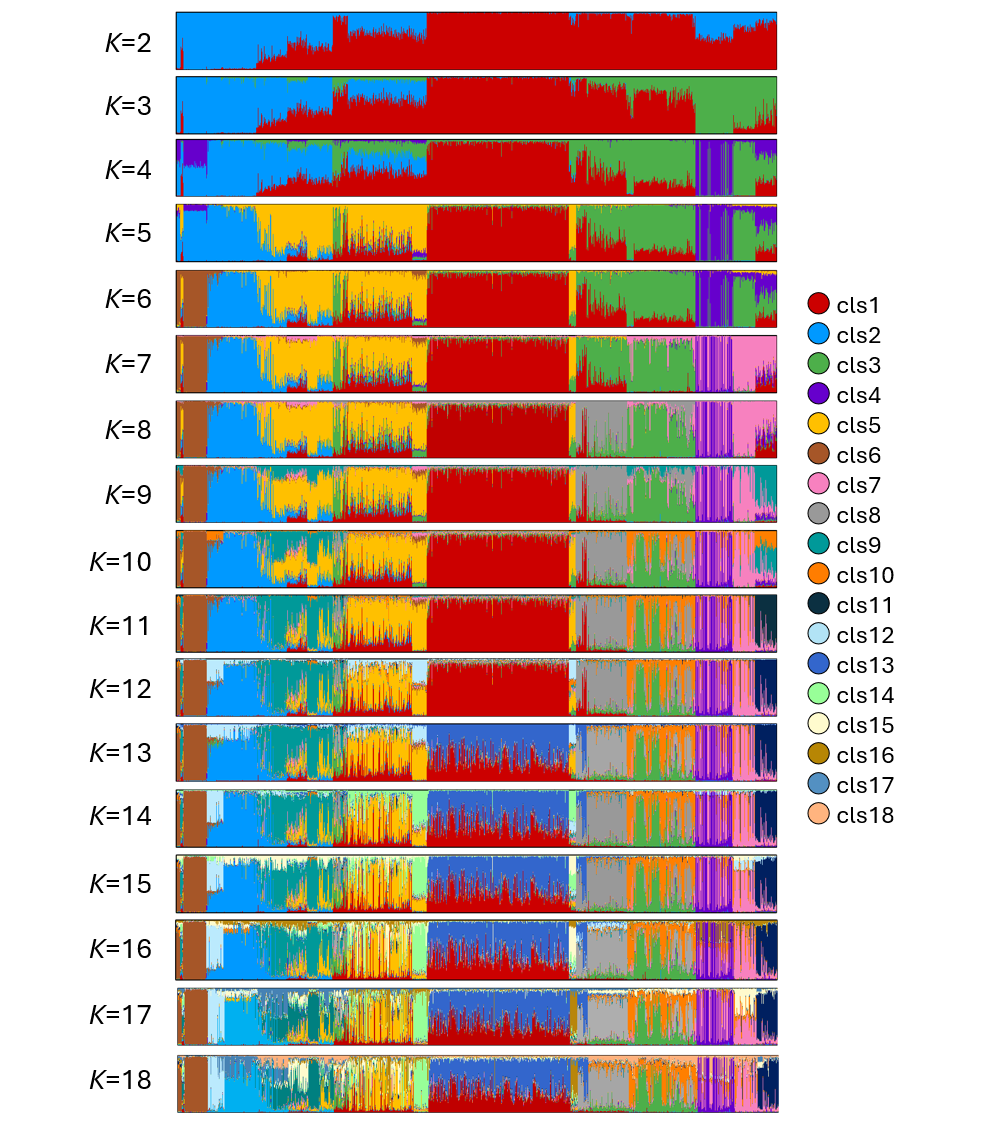

**Fig. S3.** Genetic clustering of Asian black bears based on STRUCTURE analysis for *K* = 2–18. Each vertical bar represents an individual, and colors indicate membership proportions in the inferred genetic clusters. Cluster colors were kept consistent across *K* values to illustrate hierarchical subdivision. Individuals are arranged from southwest to northeast according to geographic location. Cluster labels used in subsequent analyses were assigned only at *K* = 16, with clusters numbered Cls1–Cls16 from north to south, as shown in Fig. S4.

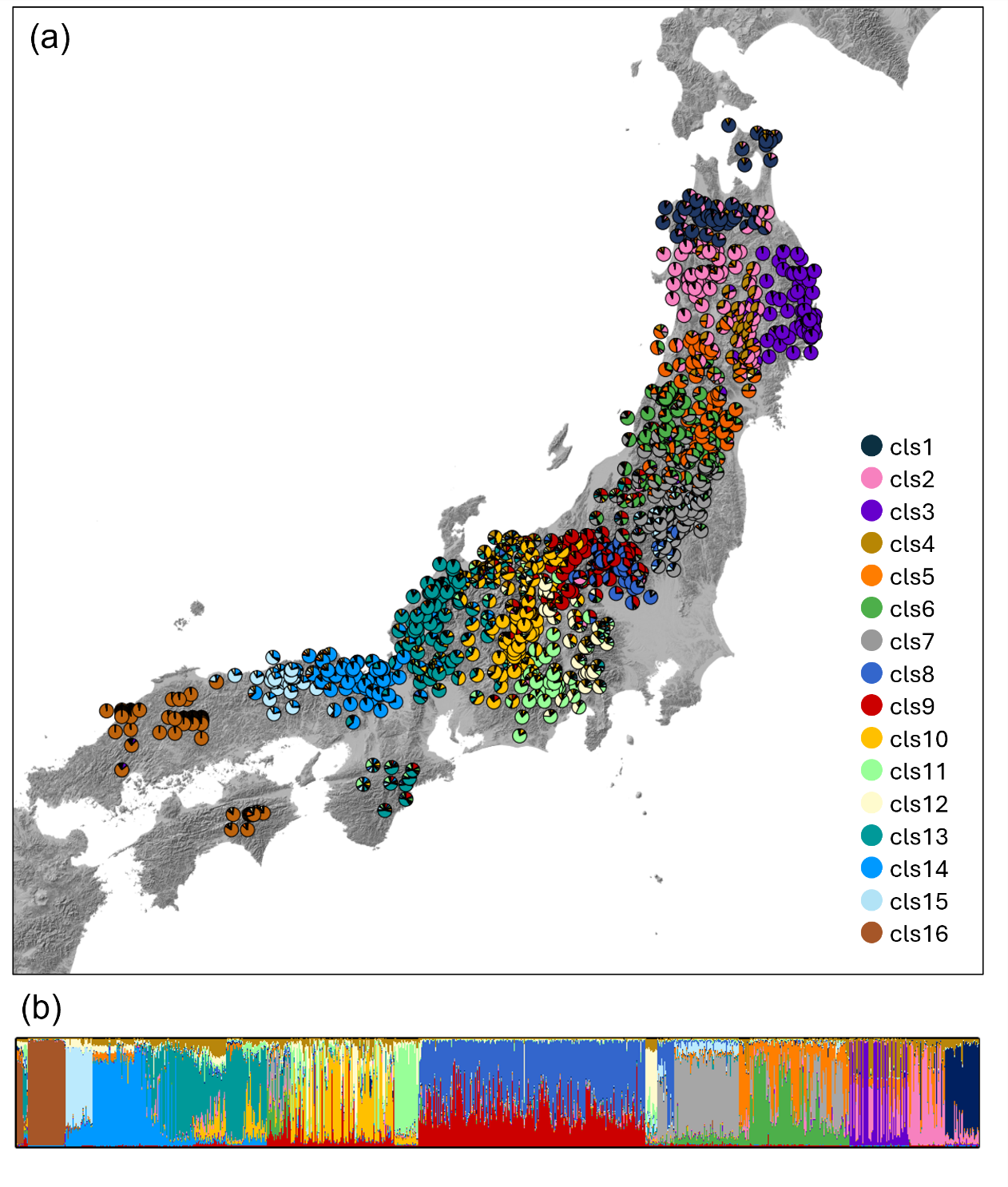

**Fig. S4.** Wide-scale genetic structure of *Ursus thibetanus* based on nuclear DNA, with inferred clusters at *K* = 16 from STRUCTURE analysis. (a) Spatial distribution of the 16 genetic clusters across Japan.　 Clusters were numbered Cls1–Cls16 from north to south. (b) STRUCTURE bar plot for *K* = 16. Each vertical bar represents an individual, with individuals arranged from south to north according to sampling location. In both panels, colors indicate membership proportions in the 16 genetic clusters.

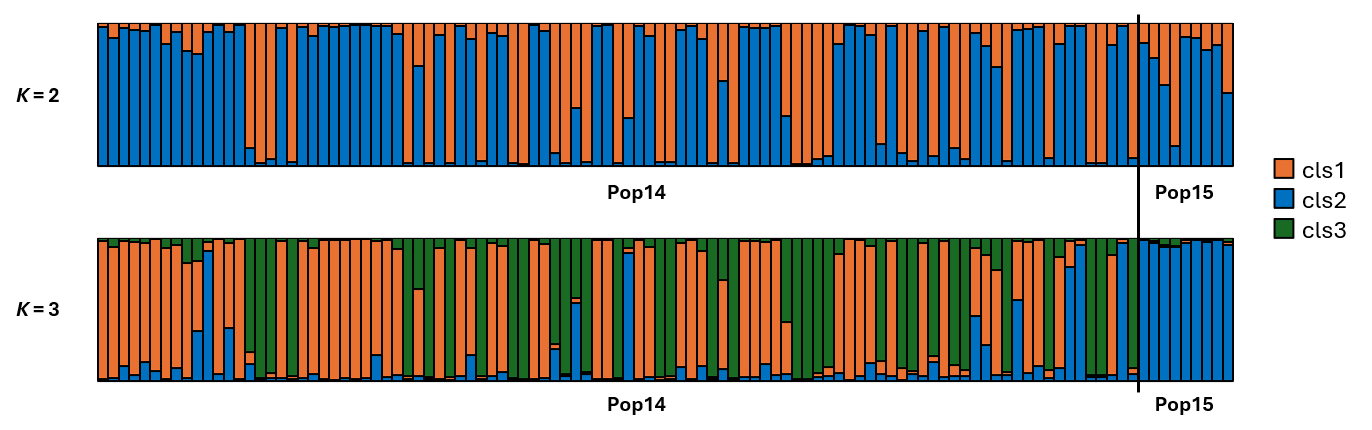

**Fig. S5.** STRUCTURE clustering results for Japanese black bears from Populations 14 (Hida–Mino) and 15 (Kii Peninsula) at *K* = 2 and 3. Each vertical bar represents an individual, with colors indicating membership coefficients for the inferred clusters. The vertical black line separates the two populations.

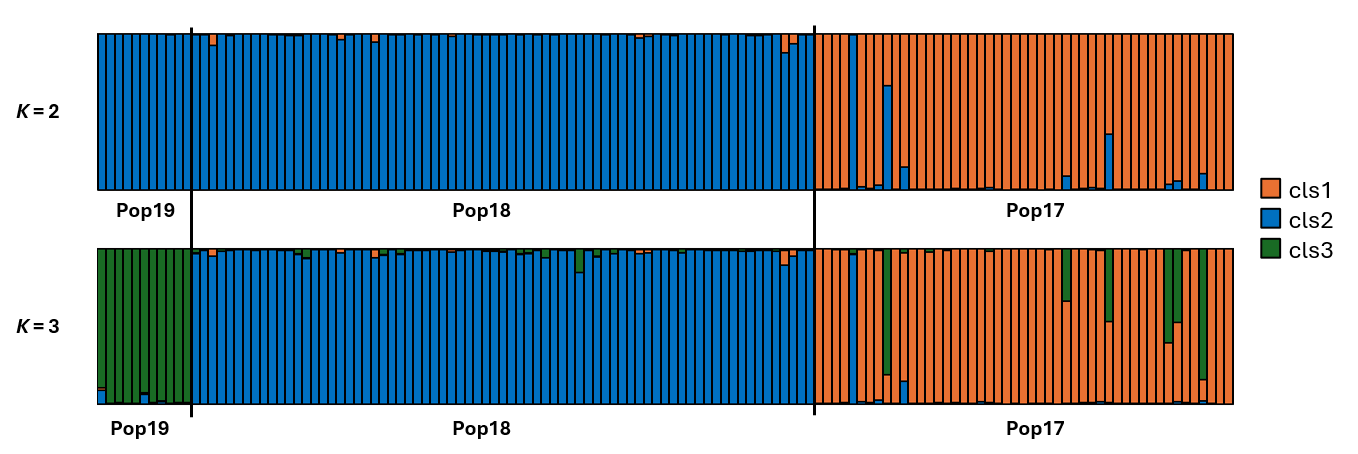

**Fig. S6.** STRUCTURE clustering results for Japanese black bears from Populations 17 (Eastern Chugoku), 18 (Western Chugoku), and 19 (Shikoku) at *K* = 2 and 3. Each vertical bar represents an individual, with colors indicating membership coefficients for the inferred clusters. The vertical black lines separate the three populations.

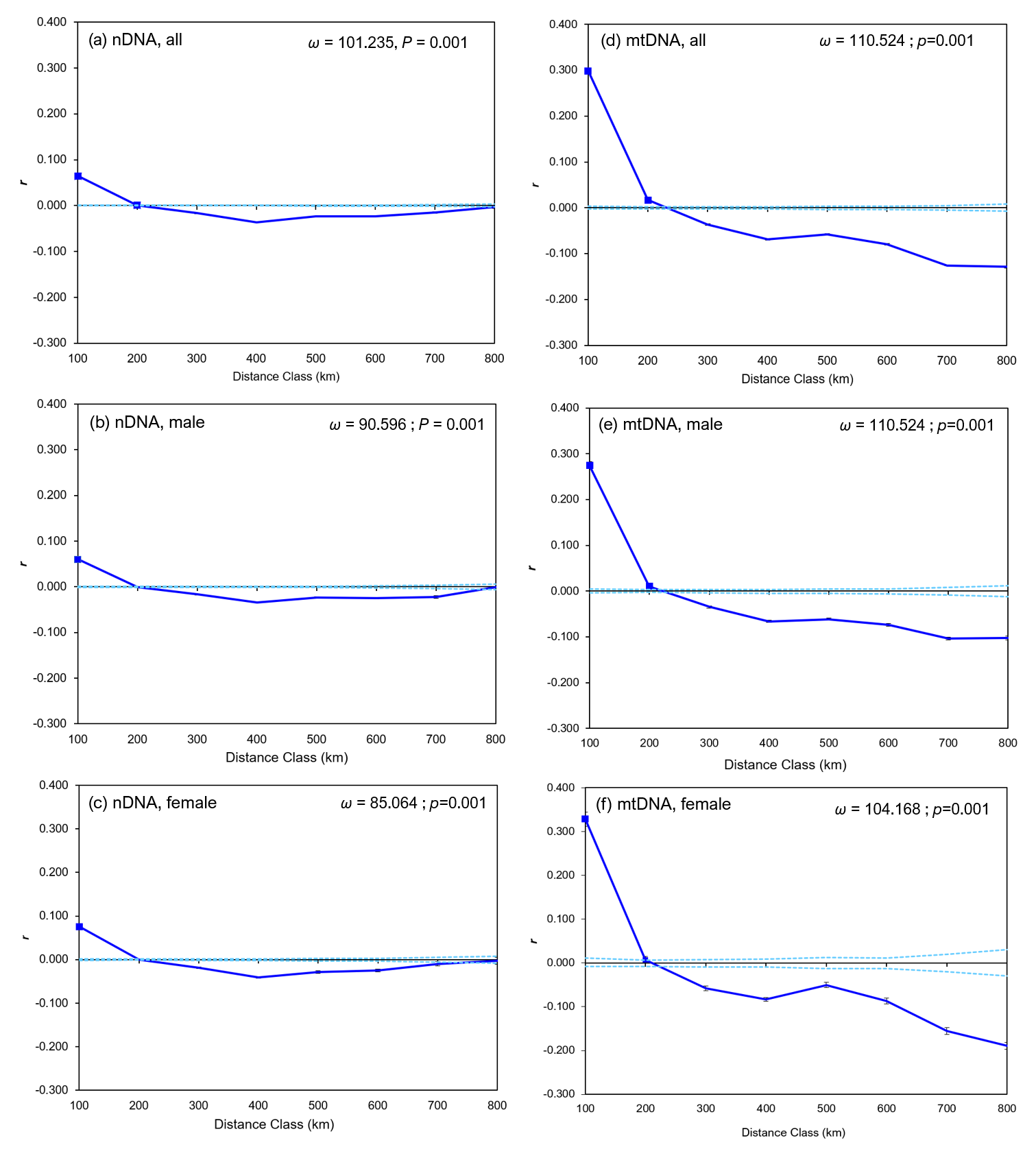

Fig. S7. Correlograms of the spatial autocorrelation for six populations: all individuals (a and d), male population (b and e), and female population (c and f), based on nuclear DNA(a–c) or mitochondrial DNA(d–f). The blue line represents genetic correlation coefficients (*r*) across spatial distance classes. Light blue dashed lines indicate the upper (U) and lower (L) confidence limits of the 95% confidence intervals. Distance classes with significant autocorrelation (*P* < 0.05) are indicated by blue square markers.

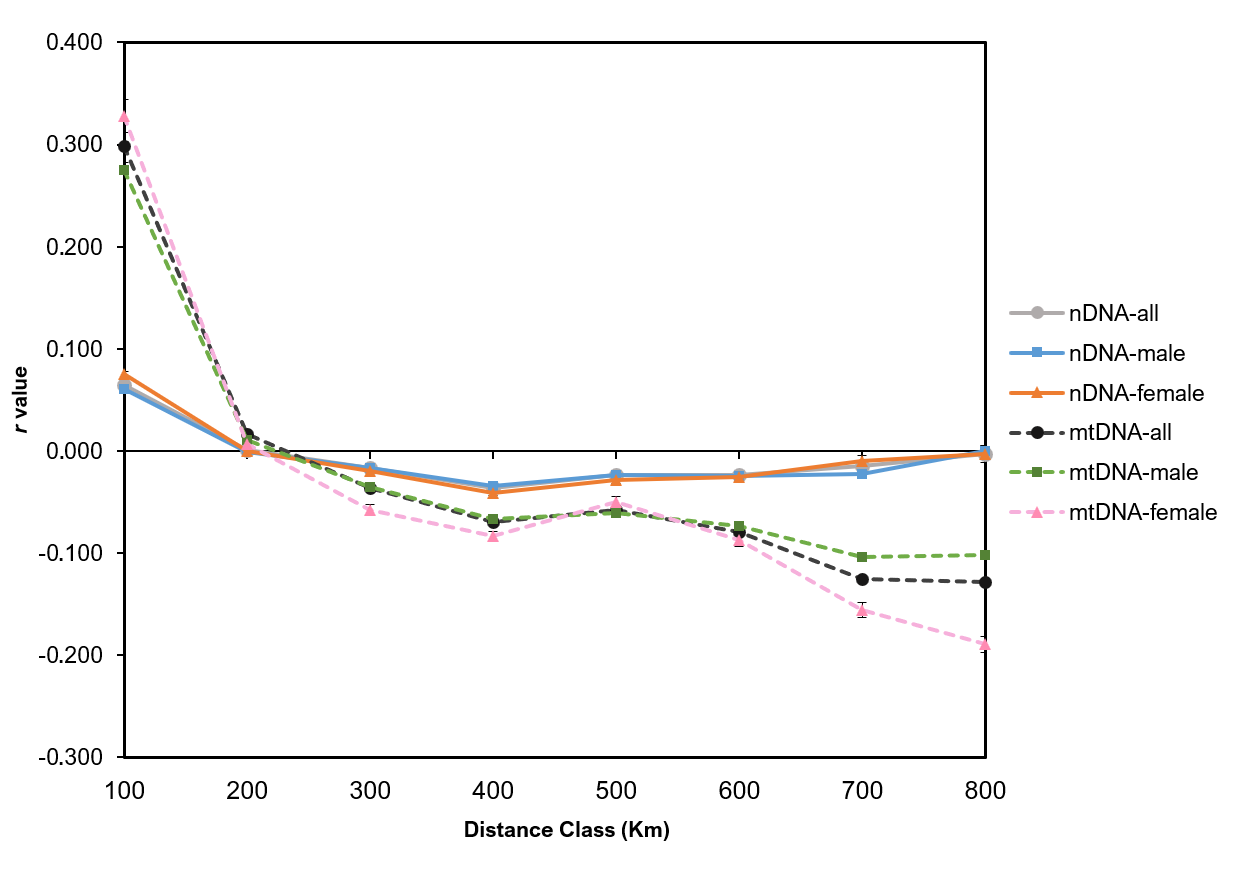

Fig. S8. Variations in genetic correlation coefficients among six populations across spatial distance classes based on both nuclear (nDNA) and mitochondrial DNA (mtDNA). Colors: gray (all individuals, nDNA), light blue (males, nDNA), orange (females, nDNA), dark blue (all individuals, mtDNA), pink (males, mtDNA), and green (females, mtDNA).
